# Predicting vertebrate olfactory neuroanatomy from modular receptor genes

**DOI:** 10.64898/2026.12.29.777400

**Authors:** Atreyo Pal, Richik Pal

**Affiliations:** Department of Genetics, Yale University, New Haven, CT 06510; College of Computing, Data Science and Society, University of California, Berkeley, CA 94720

## Abstract

Inferring complex neuroanatomical phenotypes directly from genome sequences remains difficult, especially across distantly related clades. Using genomes from 2,209 vertebrates and 121 intact chemoreceptor gene features, we built phylogenetic models that predict olfactory brain anatomy across 450 million years of evolution. We found that simple models using one to four chemoreceptor variables predict mammalian organ anatomy, such as ethmoturbinal counts, far more accurately than high-dimensional receptor models. The mammalian accessory olfactory bulb (AOB), which has been lost independently at least eight times over evolutionary time, can also be resolved exactly using these models. Given just the number of intact type 1 vomeronasal receptors (V1Rs) and whether *TRPC2* is intact, we can predict with 100% accuracy whether a mammal retains an AOB. Separately, intact type 2 vomeronasal receptor (V2R) counts perfectly distinguish bipartite (Gαi2 and Gαo) from uniform (Gαi2-only) AOBs. Combining these observations achieves a 98.2% accuracy in AOB phenotype on anatomically verified mammals (55/56 correct predictions) and provides testable predictions for 387 unexamined mammals that lack experimental data or anatomical measurements. Where the models fail to predict anatomical features, they point to lineage-specific sensory rewiring. For instance, the number of olfactory lamellae in cartilaginous fishes could not be predicted by an odorant receptor (OR) model trained on teleosts, which underpredict them 12.5-fold, because cartilaginous fishes shifted early on to microvillous V2Rs and secondary pleated lamellae. Together, these results show that tying compact genomic predictors to peripheral receptor circuits enables accurate neuroanatomical phenotype prediction across deep vertebrate divergences.

## Introduction

In the evolution of chemosensation in vertebrates, olfactory receptor gene repertoires often decouple from the sensory neuroanatomy, even for genome assemblies that are highly complete. For instance, *Homo sapiens* and the Florida manatee (*Trichechus manatus latirostris*) each retain 578 intact olfactory receptor genes, including five and eight vomeronasal type 1 receptors (V1Rs) respectively,^1^ but they both lack an adult accessory olfactory bulb (AOB)^2,3^ and carry pseudogenized copies of core vomeronasal signaling genes *TRPC2* and *ancV1R*.^4–7^ Similarly, the Steller sea lion (*Eumetopias jubatus*) and harbor seal (*Phoca vitulina*) share nearly identical odorant receptor (OR) counts (420 versus 404 respectively), yet the sea lion retains seven V1Rs, a functioning vomeronasal system and a Gαi2-positive AOB,^8^ while the harbor seal has four V1Rs, pseudogenized *TRPC2* and no AOB.^9^ Such discordant cases among species with highly complete genome assemblies define the core challenge of making genotype-to-phenotype predictions across deep splits in the vertebrate subphylum.

Prior comparative studies have correlated receptor counts with cranial or lamellar anatomy within individual vertebrate classes^1,10–13^ or used convergent gene loss and relative evolutionary rates to map known phenotypes onto candidate loci across mammals.^6,14^ More recently, deep learning on open chromatin data from a few species has been used to predict regulatory activity across hundreds of aligned genomes and then link predicted conserved enhancers to traits.^15^ However, whether intact chemoreceptor genetic repertoires can be used to accurately predict neuroanatomical phenotypes across deep vertebrate divergences and unseen orders remains untested. Here we build a modular phylogenetic prediction framework from 121 intact chemoreceptor features across 2,209 vertebrate genomes and show that this can predict unseen species’ neuroanatomy and provide insights into specific receptor pathways governing vertebrate olfactory evolution.

## Results

### Chemoreceptor repertoires across vertebrates and ecological traits

We assembled chemoreceptor gene repertoires across 2,209 vertebrate genomes published by Policarpo et al.^1^ Of these species, 1,987 can be placed on a consensus phylogenetic tree,^16^ 1,412 meet an 85% BUSCO completeness cutoff and 1,175 reach a score of ≥90% completeness (Fig. 1a and Extended Data Fig. 1a,b). To avoid assembly artefacts, we removed ambiguous, truncated and pseudogene counts from the main chemoreceptor gene predictor set, and kept 121 intact features (comprising 30 family-level summaries and 91 seven-transmembrane subfamilies) and 30 sequence-diversity measures related to receptor protein alignments (Fig. 1e and Supplementary Table 1). Seven pseudogene-fraction variables were also kept to be tested as sensitivity controls.

**Fig. 1.**
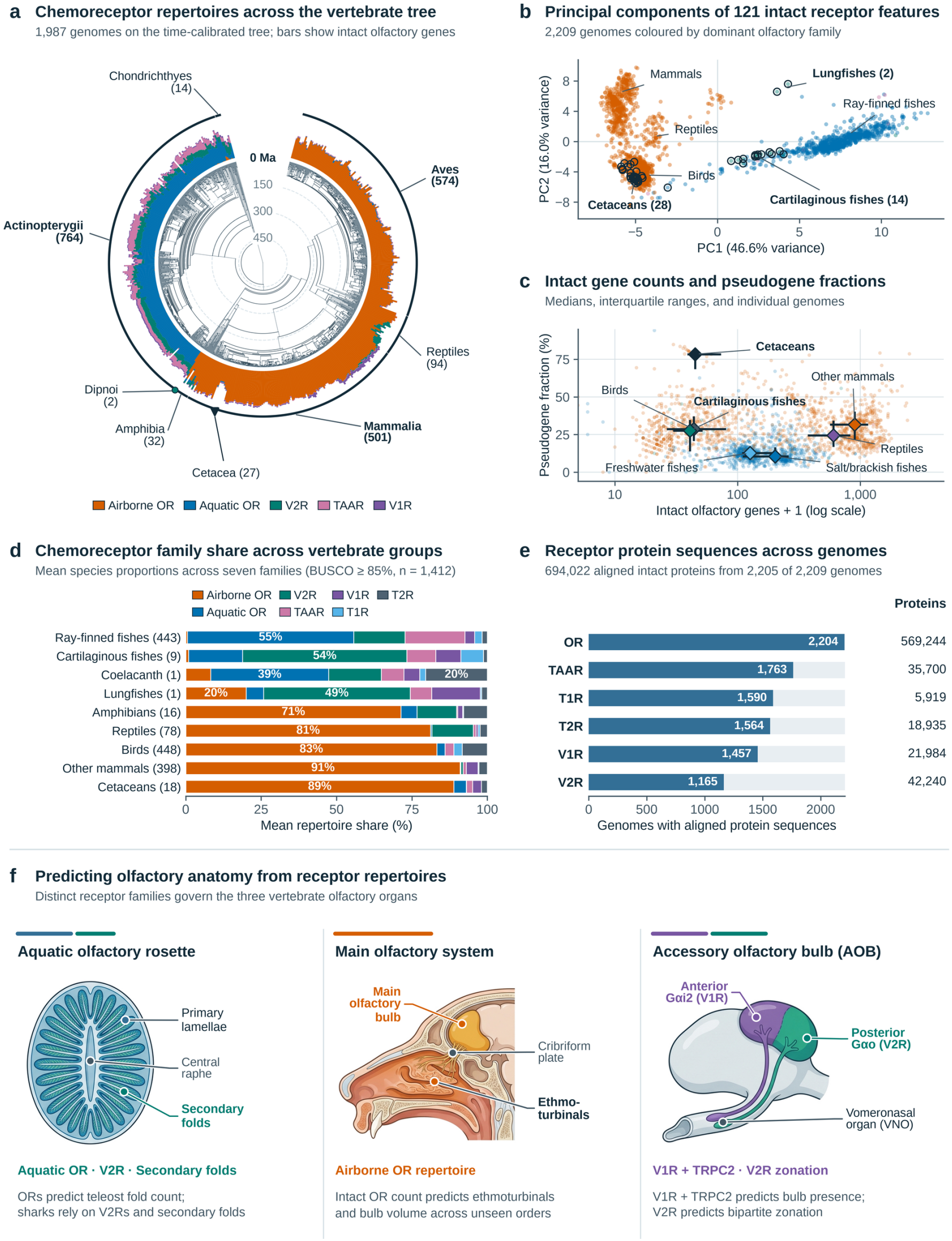
Vertebrate chemoreceptor repertoire architecture and modular olfactory neuroanatomy. **a**, The 1,987 vertebrate genomes that could be placed onto the 450 million year (Myr) phylogeny (out of 2,209 annotated) are shown here in a circular tree. The number of intact receptors across receptor families (Airborne ORs, Aquatic ORs, V2Rs, TAARs and V1Rs) is indicated by the length of the radial bars. **b**, We extracted 121 features describing the number of intact receptors across receptor families, and used them to compute principal components for all 2,209 genomes. The first two principal components, explaining 46.6% and 16.0% of the variance, are plotted with points colored according to which receptor family is most abundant, and with circles drawn around the 14 cartilaginous fishes, 28 cetaceans and 2 lungfishes. **c**, We also computed for each genome the number of intact receptors and the fraction that are pseudogenes, and these quantities are plotted against each other, along with the median and interquartile ranges for each group. **d**, The proportion of each receptor family is averaged across the 1,412 genomes with high BUSCO completeness scores (≥85%). **e**, Protein sequences for all intact receptors (694,022 from six families, across 2,205 genomes) were aligned. **f**, This summary diagram indicates how the genomic information about receptors is linked, via peripheral structures, to predicted structures in the brain and to other findings reported here (aquatic rosettes; mammalian ethmoturbinals and main olfactory bulb; vomeronasal organ and accessory olfactory bulb (AOB)).

Principal component analysis of those 121 intact features shows that major vertebrate groups cleanly separate along PC1 (Fig. 1b). Biologically, most of the variance is captured by the fact that amniotes (encompassing reptiles, birds and mammals) have a high reliance on ORs, with airborne OR genes comprising 81–91% of their intact chemosensory repertoire (Fig. 1d and Extended Data Fig. 1c). In this PC space of Fig. 1b, cartilaginous fish occupy a distinct region because vomeronasal type 2 receptors (V2Rs) account for a mean of 54% of their chemosensory genes (median 63.5% of olfactory genes), and the two lungfish species appear close to them along PC1, with the high-completeness representative (*Protopterus annectens*) showing a comparable V2R share of 49% (Fig. 1d). Another group that forms its own cluster in the plot is cetaceans, which have lost most of their olfactory receptors and have very high pseudogene contents (Fig. 1c). The overall picture of vertebrate olfactory genes is reflected in the anatomy: fish have a nasal rosette with, among others, ciliated OR/Gαolf and microvillous V2R/Gαo sensory neurons; mammals have an MOB that is the target of ciliated OR/Gαolf neurons in the ethmoturbinals and an AOB that receives VNO V1R/Gαi2 and V2R/Gαo (*TRPC2* dependent) signals to its rostral and caudal regions, respectively (Fig. 1f).

Before modeling olfactory neuroanatomy from chemosensory genetic repertoires, we tested whether intact chemoreceptor genes can predict eight general ecological and life-history traits: diet, habitat, foraging stratum, activity pattern, fish salinity, fish depth, adult body mass, and longevity (1,829 held-out test records across 339 genera and 86 orders; Fig. 2a, b, Extended Data Fig. 1d, e and Supplementary Table 2). Adding all 121 intact features lowered average prediction error by only 1.13% relative to phylogeny alone (95% genus-bootstrap CI is -2.10% to +4.27%, one-sided P = 0.24). That minuscule reduction was nearly identical to adding genome size and BUSCO completeness alone as features (+1.14%; incremental difference -0.02%). Including protein sequence diversity gave a slightly higher point estimate (+3.05%), though its confidence interval still crossed zero (95% genus-bootstrap CI of -0.22% to +6.19%). Intact chemoreceptor repertoires therefore carry little predictive signal for coarse ecological categories once phylogeny is accounted for; instead, as shown below, their predictive power lies in specific olfactory organs.

**Fig. 2.**
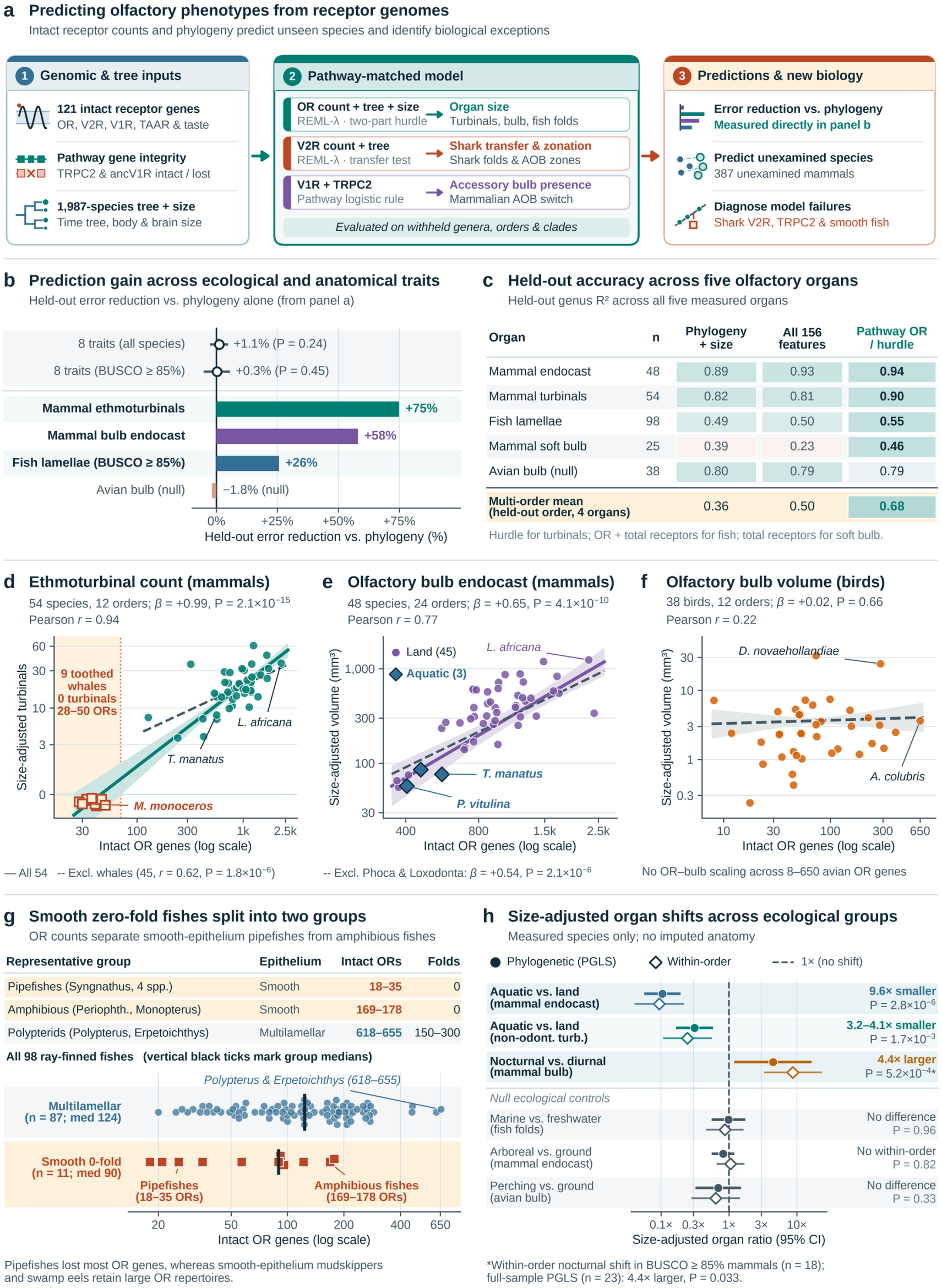
Modular genotype-to-phenotype framework predicts olfactory organs and reveals biological boundaries. **a**, Model design: combine intact chemoreceptor gene counts and pathway completeness (*TRPC2*, *ancV1R*), body or brain size and a 1,987-taxon tree to predict, for each pathway, what the phenotypes of withheld genera and orders should be. **b**, The improvement over predictions based on the tree alone, for predictions of 8 non-olfactory ecological characteristics (+1.1%, P=0.24, +0.3% for BUSCO scores ≥85%), vs olfactory anatomy (e.g. +75% for ethmoturbinals, +58% for mammal endocasts, +26% for fish lamellae at BUSCO ≥85%, -1.8% for avian bulbs). **c**, R² (on withheld genera) for the 5 different olfactory organs, using models based on the tree and size, all 156 intact features, the appropriate OR/hurdle pathway models, and the average across orders (0.36, 0.50, 0.68). **d**, Size-corrected mammal ethmoturbinals on ORs (n = 54, 12 orders, β = +0.99, P = 2.1 × 10⁻¹⁵; P = 1.8 × 10⁻⁶ without odontocetes). **e**, Mammal endocasts (n = 48, 24 orders, β = +0.65, P = 4.1 × 10⁻¹⁰). **f**, Avian bulbs (n = 38, P = 0.66). **g**, Intact OR gene counts across 98 fishes (87 multilamellar; 11 smooth zero-fold), splitting smooth zero-fold species into low-OR *Syngnathus* and high-OR amphibious *Monopterus* and *Periophthalmus*. **h**, Observed ecological ratios (versus null controls) of 3.2–9.6-fold smaller organs in aquatic mammals and 4.4-fold larger organs in nocturnal mammals.

### Predicting vertebrate olfactory organs from intact receptor genomes

We next used our 121 intact receptor gene features and pathway integrity states in phylogenetic models evaluated on withheld genera, orders, and clades for predictions on neuroanatomical phenotypes (Fig. 2a). Across five anatomical datasets on the consensus tree, namely fish olfactory lamellae (n = 98 across 34 orders),^10^ avian olfactory bulbs (n = 38, 12 orders),^17^ mammalian olfactory bulbs (n = 25, 3 orders),^18^ mammalian olfactory bulb endocasts (n = 48, 24 orders),^11^ and mammalian ethmoturbinals (n = 59 across 12 orders, with n = 54 after body-mass adjustment),^12^ we compared four model types: phylogeny plus size alone, simple predictors built from one to four receptor variables (such as OR, TAAR, V1R and V2R counts), phylogenetic ridge regression, and a 156-feature kernel combining receptor counts and sequence diversity. One to five of the species could not be placed and so were not included on the phylogenetic tree, thereby preventing the distortion of the base of the tree in these cases (Extended Data Fig. 2a).

For each of our four broad-scope endpoints (except for the primate-biased dataset of mammalian olfactory bulb volumes), we carried out exact restricted maximum-likelihood (REML)-λ phylogenetic generalized least squares (PGLS) analyses.^19^ In almost all cases, simple models, with one or two explanatory variables, were more successful in predicting anatomical measurements (or organ traits) for other orders than complicated models (Fig. 2b, c). Thus, for instance, when we used LOOO (leave-one-order-out) cross-validation to prevent predictions for a given order from being assisted by measurements of closely related species, the combination of numbers of intact ORs and of all olfactory receptors (OLRs) gave R² = 0.677, whereas phylogenetic distance and body size together gave R² = 0.365; the former also reduced the MSE (mean squared error) by 36.1% compared with the latter. Numbers of intact ORs on their own were nearly as successful (R² = 0.673, 35.9% reduction in MSE). Phylogenetic ridge regression and even the 156-dimensional kernel of all features did worse (R² = 0.570 and 0.499, respectively; 21.8% reduction in MSE for the latter; Fig. 2c). On an independent locked holdout set (n = 53), the same was true of the centered log-ratio of OLR numbers (R² = 0.723) and OR plus OLR counts (R² = 0.709) and of OR numbers alone (R² = 0.695) versus phylogeny and size (R² = 0.556) and versus all features (R² = 0.617; Extended Data Fig. 2e and Supplementary Table 3).

Among the body mass normalized counts for 54 mammals (9 toothed whales included, which lack ethmoturbinals) the number of ethmoturbinals was most strongly correlated with the number of intact ORs (β = +0.988, P = 2.1 × 10⁻¹⁵, Pearson *r* = 0.94, Fig. 2d). The same was true if only genomes with BUSCO ≥ 85% were considered (P = 2.1 × 10⁻¹²) and even when we corrected explicitly for genome size and BUSCO score (P = 9.6 × 10⁻¹⁵, Extended Data Fig. 2a). As toothed whales not only lack ethmoturbinals but also have extremely low numbers of intact ORs (28–50 in this set; 28–53 across all 11 toothed whales), we used a two-step OR hurdle model to first predict whether a mammal has ethmoturbinals and, in a second step, how many (Methods). The first step perfectly discriminated between mammals with and without ethmoturbinals (Part 1 AUROC = 1.000) and overall, the hurdle model outperformed the other models on locked-out datasets (R² = 0.918), with LOGO (leave-one-genus-out; LOGO R² = 0.901, error reduction of 44.6%) and even LOOO cross-validation (R² = 0.619, MSE reduction of 75.0%). The hurdle model also resulted in a better standardized negative log-likelihood (sNLL = 0.107, compared to 0.400 for standard Gaussian OR PGLS) and no impossible negative lower bounds of the prediction interval (0% compared to 14.8% for PGLS; for instance, *Monodon monoceros* was predicted to have 0.19 ethmoturbinals with a 90% prediction interval of 0.00–1.71, Extended Data Fig. 2d). The positive correlation of intact ORs with ethmoturbinals did not result from the inclusion of toothed whales; even after removing all nine zero ethmoturbinal mammals, the correlation remained significant and positive, and so did the gains from locked-out datasets (n = 45, β = +0.595, P = 1.8 × 10⁻⁶, LOGO gain +41.6%, LOOO gain +39.2%). The same applied when not correcting for body mass (n = 48, β = +0.571, P = 1.9 × 10⁻⁵, Extended Data Fig. 2c).

### Limits of receptor scaling models and observed ecological shifts

Examining which species had the greatest leverage and where the organ models broke down revealed several caveats to the above results (Fig. 2e–g and Extended Data Fig. 2b–e). With 48 samples, the endocasts of the olfactory bulbs of mammals increase in volume as more intact ORs are found (β = +0.651, P = 4.1 × 10⁻¹⁰, Pearson *r* = 0.77; Fig. 2e), although a major part of the success of our models in predicting this within each mammalian order comes from two mammals (the harbor seal *Phoca vitulina* and African elephant *Loxodonta africana*; however, cross-order LOOO error reduction remains 46.6% and β = +0.540, P = 2.1 × 10⁻⁶; Extended Data Fig. 2c). The volumes of olfactory bulbs of 38 bird species, on the other hand, do not correlate at all with numbers of ORs (β = +0.021, P = 0.662, λ = 0.98; Fig. 2f), but rather with total brain size and relatedness. Across 98 species of ray-finned fish (11 of which lack olfactory lamellae entirely), Gaussian PGLS models (including ORs and OLRs, LOGO R² = 0.552, or ORs alone R² = 0.536, sNLL = 0.979) slightly outperformed our hurdle model (R² = 0.426, sNLL = 1.058), but the hurdle model at least did not predict nonsensical negative values for the number of lamellae (0%, as opposed to 6.1–11.2% of the time for Gaussian PGLS) and encompassed 100% of the zero-lamella species (Extended Data Fig. 2d). The hurdle model also showed that while, among the rest, more lamellae do correspond to more ORs (β = +0.621, P = 1.5 × 10⁻⁴ for BUSCO ≥ 85%; Extended Data Fig. 2b), the lamella-free species comprise not only the OR-poor pipefishes, but also many, often amphibious, OR-rich species (e.g. median 90 ORs, with the largest being 294 OLRs from *Monopterus albus*; Part 1 AUROC = 0.747; Fig. 2g). Finally, the held-out organ predictions remained consistent when applied only to the most completely sequenced species (BUSCO ≥ 85%; Extended Data Fig. 2e).

We can also look for such ecological-anatomical associations by applying phylogenetic contrasts to the anatomical data themselves (Fig. 2h and Supplementary Table 4). We find none in fish: lamellar counts are not linked to either salinity (PGLS P = 0.961) or depth (PGLS P = 0.920). Nor are they present in birds, where olfactory bulb sizes do not differ among lifestyles (PGLS P = 0.186–0.333 for various contrasts), or within mammalian orders with respect to arboreality (endocast size P = 0.821; number of ethmoturbinals P = 0.832). The olfactory anatomy of aquatic mammals, though, is indeed much reduced: corrected for body size, endocast volume falls precipitously (β = - 0.982, P = 7.7 × 10⁻⁹; the slope for uncorrected values is +0.609) and so does the number of ethmoturbinals, both before (13 aquatic of 45 species, β = -2.158, P = 6.7 × 10⁻⁵) and after body-size adjustment (11 aquatic of 41 species, β = -2.617, P = 1.8 × 10⁻⁷; non-odontocetes 3.2 to 4.1-fold smaller, within-order P = 1.7 × 10⁻³). Nocturnal mammals, conversely, possess expanded olfactory bulbs (β = +0.648, P = 0.0325) and increased numbers of ethmoturbinals (β = +0.763, P = 0.0448).

### Cross-clade prediction limits point to lineage-specific sensory rewiring in cartilaginous fishes and sharks

We investigated whether the lack of OR correlation after some 450 million years of independent evolution in the Chondrichthyes and Osteichthyes could be explained in this way, looking at 11 endpoints with REML and ML-λ PGLS, Brownian motion (BM) and Ornstein–Uhlenbeck (OU; n = 5,000) Monte Carlo simulations, stem-shift likelihood ratio tests (LRTs) and OU-nugget models (Extended Data Fig. 3a and Supplementary Table 5). Among the 1,317 vertebrates with ≥ 85% BUSCOs that we were able to place on our phylogenetic tree (including 9 chondrichthyans from 6 orders, all 9 with more V2Rs than ORs), the chondrichthyans showed the greatest tendency, of all vertebrates, to have a preponderance of V2Rs (median, 63.5% of olfactory receptors; V2R/(OR+V2R) ratio stem-shift, δ = +0.520, Holm P = 1.5 × 10⁻⁶; proportion V2R stem-shift, δ = +0.409, Holm P = 5.1 × 10⁻⁶; Fig. 3a, b). At the other extreme, for example, the lungfish *Protopterus annectens* has 261 ORs as well as V2Rs, while in some groups such as the cetaceans, both families are heavily depleted.

**Fig. 3.**
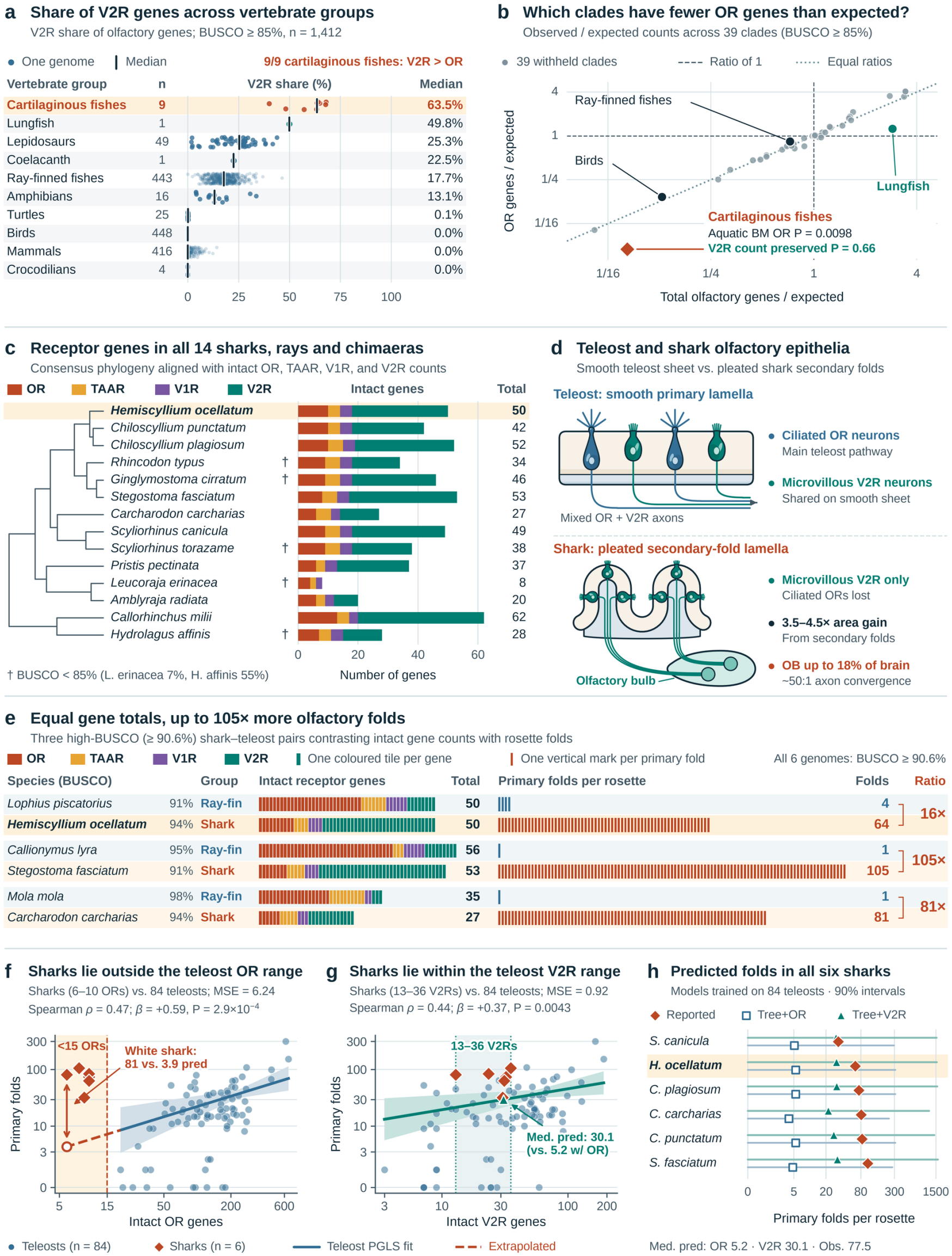
Ancient V2R dominance, lamellar compensation, and cross-clade transfer inversion in cartilaginous fishes. **a**, Proportion of V2Rs among functional olfactory receptors in the 10 vertebrate groups that passed the high-BUSCO (≥85%) threshold (n = 1,412), highlighting the cartilaginous fishes (9 genomes, V2R median = 63.5%, all 9 > OR). **b**, Number of receptors across 39 clades left out of the analysis, compared with the predicted number; only the cartilaginous fishes show such a dramatic shortfall in ORs (P = 0.0098 for this aquatic clade, BM model; P = 0.66 for V2R number). **c**, Phylogenetic tree of cartilaginous fish genomes (14), and numbers of functional ORs, TAARs, V1Rs and V2Rs (†, BUSCO <85%). **d**, Schematic of olfactory epithelium in a teleost (smooth, with ciliated OR neurons and microvillous V2R neurons) and in a shark (folded secondary lamellae, with only microvillous V2R neurons, increasing surface area 3.5–4.5-fold, and olfactory bulb comprising up to 18% of the brain). **e**, Three examples (all with BUSCO ≥90.6%) of OR and V2R numbers and fold numbers (one box per gene, one tick mark per fold) illustrating the large differences (16-fold, 105-fold, and 81-fold gaps) between sharks and teleosts. **f**, Sharks (6–10 ORs) do not overlap with teleosts (20–655 ORs), so OR number cannot be transferred from one to the other (MSE = 6.24). **g**, Sharks (13–36 V2Rs) do overlap with teleosts (3–189 V2Rs), and V2R number can be transferred with 85% less error (MSE = 0.92). **h**, Reported versus predicted numbers of folds (90% prediction intervals) in the six sharks with high-BUSCO values.

In the case of bounded versus unbounded log representations, the disparity in rates among lineages was a factor of 45.6 (Extended Data Fig. 3b). Both ML-λ and OU-plus-nugget indicated with high confidence that cartilaginous fishes have fewer ORs, using a variety of unbounded representations, such as ln(1 + OR) (ML-λ, P = 0.0014; class-Holm adjusted P = 0.0254; OU-plus-nugget, P = 3.4 × 10⁻⁷), centered log-ratio OR (ML-λ, P = 0.0160; OU-plus-nugget, P = 0.0030), the logit of the proportion of ORs (P = 0.0202) and the log of OR/V2R (P = 0.0390). These findings were robust to limiting the analysis to BUSCO ≥ 90% genomes and/or including other covariates (Extended Data Fig. 3a). If, instead, we consider the 1,317 vertebrates under a common pure BM model (λ = 1.0), then there is indeed a shortage of ORs in the bounded representations (P = 2.4 × 10⁻⁴), but not for -log OR/V2R (P = 0.363) and centered log-ratio V2R (P = 0.382). This is because most of the 877 amniotes have values close to zero for V2R proportions (4.89 times slower BM rates than ray-finned fishes) but many of them also lack V2Rs, resulting in much (9.32 times) faster BM rates on the log-odds scale than for ray-finned fishes (Extended Data Fig. 3b). If we focus on pure BM for just aquatic gnathostomes (BUSCO ≥ 85%, n = 422, nine of which are cartilaginous fishes) then this problem disappears, and pure BM does find the deficiency of ORs (ln(1 + OR), LRT P = 0.0098, Monte Carlo P = 0.0166; logit OR proportion, P = 0.0428; centered log-ratio OR, P = 0.0475) and the elevated V2R share (P = 0.0247), and ML-λ finds it as well. Cartilaginous fishes do not have fewer V2Rs (P = 0.43–0.66; median is 31 versus 41 for ray-finned fishes from Fig. 3a, c and Extended Data Fig. 3a).

Another interesting example is that of sharks, who, despite their paucity of OR genes, develop much larger olfactory rosettes than teleosts with a similar total olfactory receptor (OLR) count. Three examples, from the three best (all ≥90.6% complete, by BUSCO) shark-teleost pairs, illustrate this (Fig. 3d,e, Extended Data Fig. 3d–f and Supplementary Table 6): the 64 lamellae of the rosette in *Hemiscyllium ocellatum*, compared to the 4 in the rosette of *Lophius piscatorius*, even though both have 50 OLRs; the 105 lamellae versus 1 in *Stegostoma fasciatum* and *Callionymus lyra*, respectively; and the 81 versus 1 in *Carcharodon carcharias* and *Mola mola*, respectively.^20^ Previous studies have described a number of ways that sharks make up for their dearth of ORs. Much of the shark olfactory epithelium, for example, is devoted to microvillous neurons expressing V2Rs, Gαo and TRPC2 (in *Scyliorhinus canicula*, 81.0% of neurons labeled with *v2r1* are located on primary olfactory lamellae, while 72.5% of those labeled with *taar1a* are on secondary folds).^21–23^ The secondary folds of the olfactory epithelium may be pleated, multiplying the total olfactory epithelial area in *S. canicula* by a factor of 3.50–4.45 (and that of 14 chondrichthyan species by 1.70–5.95).^24^ Many olfactory neurons may share a single glomerulus in the olfactory bulb (in the case of *Chiloscyllium punctatum* the ratio is approximately 50:1; the ratios across 21 elasmobranchs range from 16:1 to 158:1).^25,26^ And the olfactory bulbs can be markedly enlarged (up to 18.0% of the brain in *C. carcharias*).^27,28^

The best way to predict lamellar number in teleosts (tree-based, BUSCO ≥ 85%, n=84, 30 orders) is from phylogeny and number of ORs (R² (leave-one-out) = 0.435, compared to 0.277 using phylogeny alone; β = +0.587, P = 2.9 × 10⁻⁴, Spearman’s ρ = 0.47, reduction in order-bootstrap error = 21.9%, 95% CI: [1.1%, 37.9%]; Fig. 3f–h, Extended Data Fig. 3c and Supplementary Table 7). The number of V2Rs also correlates positively with number of lamellae (β = +0.369, P = 0.0043, Spearman’s ρ = 0.44, error reduction = 13.9%, 95% CI: [-0.9%, 25.6%]; Fig. 3g-h). However, the number of ORs in the six sharks for which we know the number of lamellae (BUSCO 85.8–94.3%; 6– 10 ORs) is much lower than in teleosts (20–655), so using the teleost OR-based predictor results in a mean squared error (MSE) of 6.240 (up from 0.488 for phylogeny alone on sharks, and 0.982 for leave-one-out tests within teleosts) and a median of 5.2 (versus 77.5 observed) lamellae (a 12.5-fold underprediction, 3.9 vs 81 for *C. carcharias*). Other methods (4-family PGLS, MSE=7.893; ridge regression, MSE=3.947) also predict very few lamellae. On the other hand, the numbers of V2Rs in sharks (13–36) and teleosts (3–189) overlap, so if we use V2R numbers rather than OR numbers, the MSE for sharks drops by 85.2% to 0.921 and the median number of lamellae predicted is 30.1, which is closer to the observed numbers. Note that the proportion of V2Rs does not correlate with the number of lamellae in teleosts, so it is not used to predict the latter (P = 0.35).

### V1R repertoires and *TRPC2* integrity predict mammalian AOB loss

A sample of 118 cases from the primary literature (114 of them mapped to the consensus tree above, in 20 orders; Supplementary Table 8) were used to represent the anatomical presence/absence of the AOB, covering eight separate AOB losses (in Sirenia, Catarrhini, Cetacea, Phocidae and 4-5 groups of bats).^2,3,8,9,29–31^ These were combined with the presence/absence of ORFs for *TRPC2* (in a sample of 153 mammals, 144 directly verified) and *ancV1R* (140 directly verified; Supplementary Table 9) from the literature.^4–7,31–33^

Considering only the 107 tree-placed mammals with an intact main olfactory bulb (spanning 19 orders, and including 74 AOB-bearing and 33 AOB-lacking species in 8 AOB loss events; Fig. 4a,c,f), we found that a logistic regression using the number of intact V1R genes and an indicator of whether *TRPC2* is intact (or not, or unknown) correctly predicts AOB presence/absence for 106/107 mammals (99.1%) when orders are tested in turn. The logistic model (logit P(AOB = 1) = -6.343 + 3.548 ln(1 + V1R) + 3.959 s, where s = -1 if *TRPC2* is a pseudogene, 0 if unknown, and 1 if intact) has LOOO Brier score 0.0207 (AUROC 0.994) and, with the 26 clades as leave-one-out units (LOCO), has Brier score 0.0203 (AUROC 0.995). It has 100% specificity for primates and 96.0% specificity for non-primates. This is much better than phylogeny only (Brier 0.2360) or phylogeny plus OR or total OLR (Brier 0.1542 and 0.1398; 32% and 52% specificity for non-primates respectively), and better even than V1R genes only (Brier 0.0422) or all 121 intact features (Brier 0.0506; 88% specificity for non-primates) or all 151 intact features and sequence features (Brier 0.0617; Fig. 4d, e). 50,000 clustered (by LOCO clade) bootstrap samples give a significant (P = 0.011) Brier reduction of 0.0390 over all 121 features, and a significant (P = 0.035) Brier reduction of 0.0226 over V1R genes alone (Extended Data Fig. 4b).

**Fig. 4.**
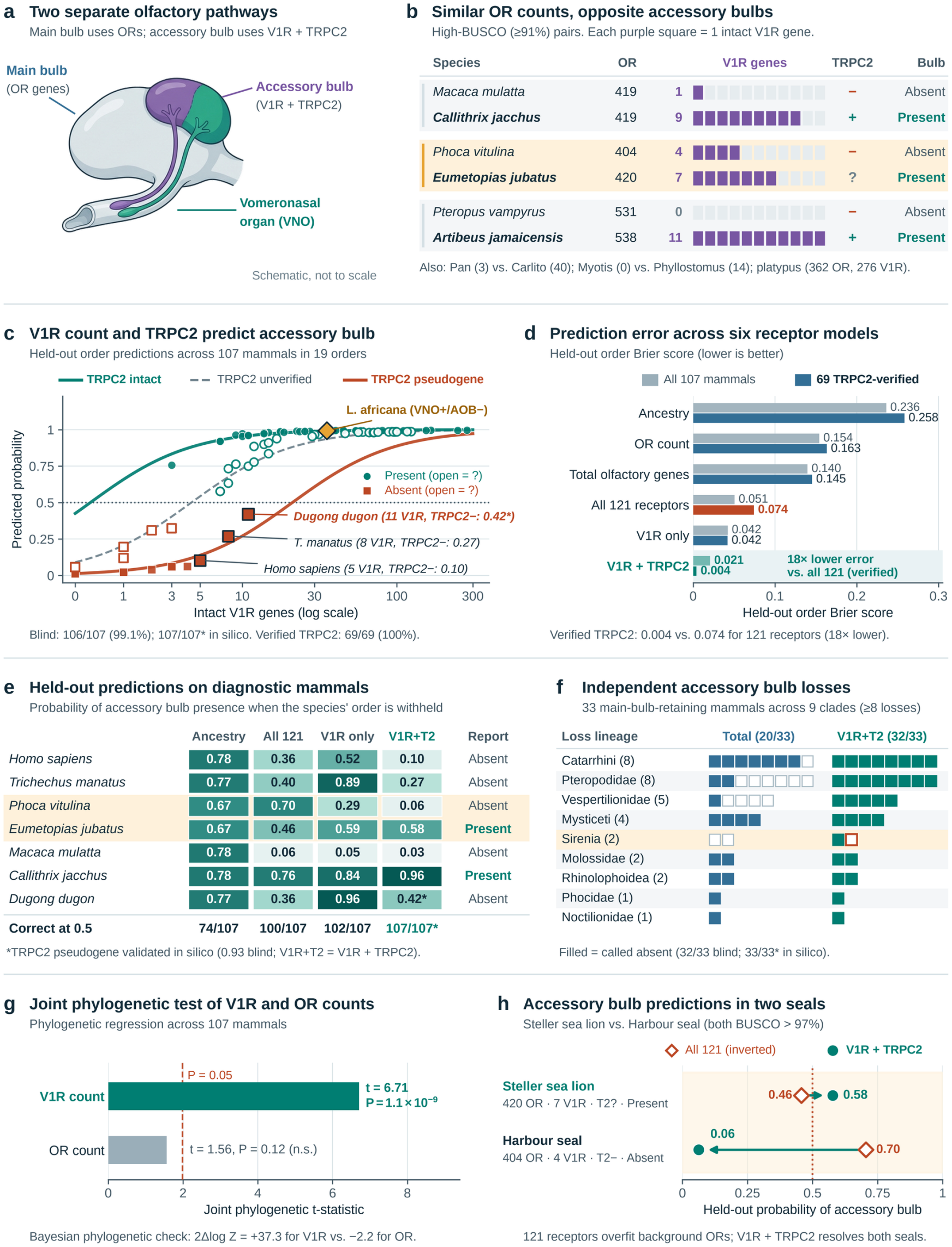
Sparse V1R and *TRPC2* pathway logic resolves mammalian AOB loss across independent losses. **a**, The main olfactory bulb (for OR genes) and vomeronasal organ/accessory olfactory bulb (for V1R and *TRPC2* genes) in mammals. **b**, Each purple square marks one intact V1R alongside *TRPC2* status, for high-BUSCO (≥91%) OR-matching pairs (*Macaca* versus *Callithrix*, *Phoca* versus *Eumetopias*, *Pteropus* versus *Artibeus*). **c**, How well (106/107 mammals blind, 99.1%; 107/107* after *in silico Dugong dugon TRPC2* validation, 69/69 verified *TRPC2* mammals, 100%) the number of intact V1Rs and status of *TRPC2* predicts AOB presence across 107 mammals from 19 held-out orders, marking *Homo sapiens*, *Trichechus manatus*, *Dugong dugon*, and discordant *Loxodonta africana*. **d**, How well (Brier score) different models predict this across all 107 mammals and the 69 verified *TRPC2* mammals (0.004 versus 0.074 for the 121 receptors, 18-fold lower). **e**, Held-out AOB probabilities for seven illustrative mammals given various inputs (all 121 receptors, only V1Rs, V1Rs + *TRPC2*) and phylogenetic ancestry (106/107 correct blind; 107/107* after *in silico D. dugon TRPC2* validation). **f**, Per-species recall across all 33 main-bulb-retaining AOB-absent mammals in nine clades representing ≥8 losses (20/33 for total genes versus 32/33 blind and 33/33* *in silico* for V1R + *TRPC2*). **g**, That V1R (but not OR) gene numbers are associated with AOB retention or loss (V1R: t = 6.71, P = 1.1 × 10⁻⁹; OR: P = 0.12). **h**, How 121 receptors invert *Eumetopias jubatus* (0.46) and *Phoca vitulina* (0.70), whereas V1R + *TRPC2* separates them accurately (0.58 versus 0.06).

The absence of annotations for *TRPC2* did not correlate with the presence/absence of the AOB (not significantly different for AOB absent/present: 24.2% / 40.5% respectively; Fisher P = 0.128) and had no effect on the model (Extended Data Fig. 4d). Using only mammals for which *TRPC2* sequences have been confirmed (69 mammals, 17 orders), all 69 mammals were correctly classified (100% accuracy) and the LOOO Brier score for the model was 0.0041 (LOCO 0.0033), which is 18 times lower than the 121-feature model (0.0742; bootstrap P < 2 × 10⁻⁵; Fig. 4c, d). The three-parameter model also outperformed the others in all 10 additional tests we performed, for example when we limited ourselves to genomes with a BUSCO score above 90% (Brier = 0.0280), or when we controlled for genome size and BUSCO score by an internal cross-validation (Brier 0.0227), or against a control using V1R pseudogene fraction alone (Brier 0.0399; Extended Data Fig. 4a, c, d).

Adding whether *TRPC2* is intact resolves all remaining cases where a species has intact V1Rs but no AOB (Fig. 4b,c,e,h). For example, it reduces the likelihood of an AOB in *Homo sapiens* from 0.522 to 0.103 (human V1Rs, of which there are five, are expressed in the main olfactory epithelium and signal via cAMP^34,35^), and in *Trichechus manatus* from 0.892 to 0.270 (eight V1Rs but a pseudogene *TRPC2* and, in addition, five breaks in its *ancV1R*^6,7^). It also reduces the likelihood for *Phoca vitulina* from 0.293 to 0.063 (four V1Rs and pseudogene *TRPC2*). By contrast, the 121-feature model fails on the two pinnipeds, giving the pinniped without an AOB (*P. vitulina*, 0.705) a higher AOB likelihood than the one with an AOB (*Eumetopias jubatus*, 0.457; Fig. 4h). The V1R/*TRPC2* combination also distinguishes all five of the high completeness (BUSCO ≥ 90.8%) OR-matched pairs of species (the marmoset *Callithrix jacchus*^36^ and the rhesus macaque *Macaca mulatta*,^37^ the tarsier *Carlito syrichta* and the chimpanzee *Pan troglodytes*,^38^ *Artibeus jamaicensis* and the flying fox *Pteropus vampyrus*, *Phyllostomus hastatus* and the little brown bat *Myotis lucifugus*,^29,39^ and *E. jubatus* and *P. vitulina*^8,9^), and also the platypus (*Ornithorhynchus anatinus*, 362 ORs, 276 V1Rs^40,41^) and *H. sapiens* (Fig. 4b,e and Supplementary Table 10). Multiple regressions over all 107 species do not find any effect of OR number beyond V1R number, in either phylogenetic logistic regression (V1Rs: z=2.93, P=0.0034, Laplace 2Δlog Z =+37.35; ORs: z=0.52, P=0.605, 2Δlog Z =-2.25) or ML-λ PGLS (V1Rs: t=6.71, P=1.1 × 10⁻⁹; ORs: P=0.121; Fig. 4g).

Of the 107 mammals, only one, the dugong (*Dugong dugon*), initially appears to violate our rule. The dugong does not have an AOB,^42^ but it does possess 11 complete V1Rs and had no previously reported functional *TRPC2* status. If the status is unknown, the model gives a predicted AOB probability of 0.926, which would be an incorrect prediction. However, checking the gap-free dugong genome (GCA_030035585.1, chromosome 8) *in silico* shows that *TRPC2* is a pseudogene, sharing a 26-bp exon 15 frameshift deletion and an exon 9 GT-to-AT splice-donor mutation with *T. manatus* plus dugong-specific frameshifts and stop codons (Methods and Supplementary Table 11). This lowers its predicted AOB probability to 0.420 and keeps the prediction streak perfect across all 107 mammals (at the score cutoff of 0.5; Fig. 4e). The African elephant (*Loxodonta africana*) is the only other animal we could find among public databases (not included in our initial set of 107 mammals) to break the rule (Fig. 4c, e and Extended Data Fig. 4e, f). It has 36 V1Rs, a full *TRPC2* and *ancV1R*, and a peripheral VNO, but apparently no AOB^43^ (while having a predicted probability 0.993 from our model). Even so, if we include *L. africana* in our assessment, the three-parameter prediction is still better (Brier = 0.0336) than the 121-feature prediction (Brier = 0.0646; Supplementary Table 12).

### V2R counts separate three-state AOB zonation and generate a 501-mammal atlas

In mammals with an AOB, there are two types of arrangement for the vomeronasal projections. Either the AOB itself is divided into two parts, an anterior part receiving Gαi2/V1R inputs and a posterior part receiving Gαo/V2R inputs; or the whole AOB receives only the Gαi2/V1R inputs (Fig. 5a).^44,45^ From 23 mammals on the phylogenetic tree (covering 9 orders, with at least 91.5% BUSCOs complete), for which we could obtain such Gαi2/Gαo information, 9 (spanning 4 orders) were found to have the first (bipartite) arrangement and 14 (from 5 orders) the second (uniform) arrangement (P = 0.0079 for orders). The numbers of intact V2Rs differed sharply between the two arrangements: 6 to 142 for the bipartite cases and 0 to 3 for the uniform cases (Fig. 5c). Indeed, the number of intact V2Rs alone was sufficient to predict which of the two arrangements a mammal would have (P(Bipartite | V2R) = exp(-6.284 + 3.831 ln(1 + V2R)) / (1 + exp(-6.284 + 3.831 ln(1 + V2R))) with a breakpoint at 4.16 intact V2Rs). LOOO cross-validation showed 100% accuracy (23/23) with this method (Brier score 0.0331, AUROC 1.000), as compared to, for example, just using phylogeny (Brier 0.2650), or phylogeny and ORs (0.3029), or phylogeny and V1Rs (0.1692, 82.6% accuracy), or all 121 features (0.1389). A maximum likelihood, phylogenetic λ-regression analysis indicated a significant relationship between the type of AOB zonation and the number of V2Rs (t = 5.40, P = 3.3 × 10⁻⁵), but not of V1Rs (P = 0.398) or ORs (P = 0.734).

**Fig. 5.**
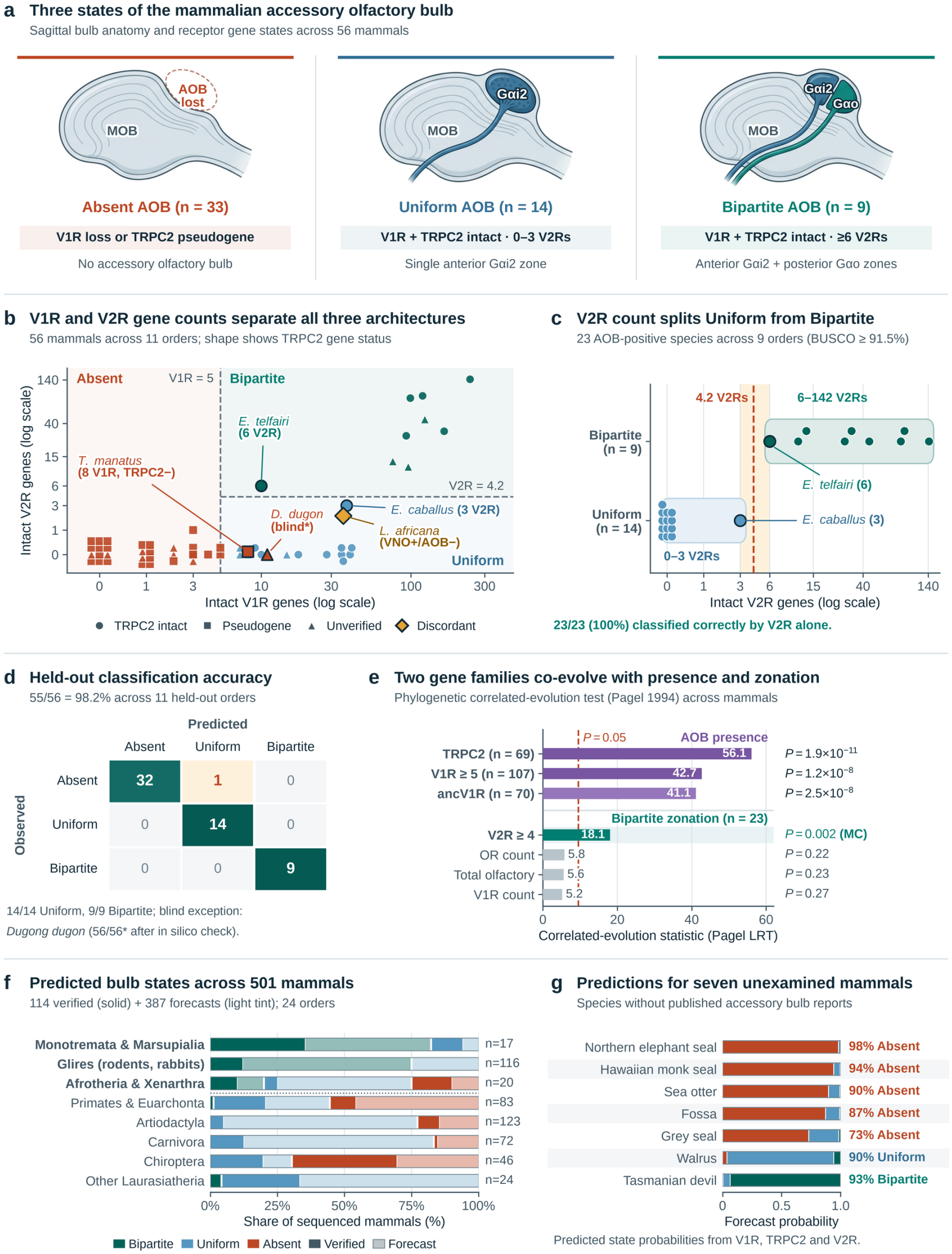
Orthogonal V2R control of three-state mammalian AOB architecture and prospective 501-mammal atlas. **a**, The three possibilities for the mammalian AOB (33 Absent, 14 Uniformly Gαi2, 9 Bipartite: anterior Gαi2, posterior Gαo) and corresponding numbers of V1R, *TRPC2* and V2R genes. **b**, Plots (logarithmic scales) of the number of intact V1Rs against intact V2Rs colored by AOB state with symbol shape indicating *TRPC2* status for the 56 mammals for which we could verify the state (11 different orders, and *Loxodonta africana* which does not fit). **c**, The number of intact V2Rs in the 23 mammals (9 orders, all BUSCO ≥91.5%) with an AOB, separated into Uniform (0-3 V2Rs, max is *Equus caballus* with 3) and Bipartite (6-142 V2Rs, min is *Echinops telfairi* with 6) with none overlapping the other (23/23 = 100%). **d**, Out-of-order 3 × 3 confusion matrix (55/56 = 98.2% correct; all 14 Uniform and all 9 Bipartite recalled, blind exception *Dugong dugon*, resolved to 56/56* after *in silico TRPC2* validation). **e**, Tests based on Pagel’s (1994) method for correlated evolution, showing AOB presence is correlated to *TRPC2*, V1R and *ancV1R* (P ≤ 2.5 × 10⁻⁸) and Bipartite only to ≥4 V2Rs (Monte Carlo P=0.002; not to OR, all olfactory or V1R, P = 0.22–0.27). **f**, Predicted states for all 501 sequenced mammals (24 orders in 8 superorders; 114 known = solid, 387 predicted = lighter color). **g**, Predictions for 7 mammals for which an AOB has not been reported.

Eight of the nine bipartite species examined here have 76 or more V1Rs, versus 41 or less for the uniform species; if we exclude three cases and set n = 20 (particularly excluding the lesser hedgehog tenrec *Echinops telfairi*^46^), then 20/20 of the classifications by phylogeny and V1R number are correct (Brier 0.0276, versus 0.0311 for V2R; Extended Data Fig. 5d). Thus, the number of V2R and V1R genes only allows the two kinds to be distinguished in part because *E. telfairi* (10 V1R, 6 V2R, bipartite^46^) and the rock hyrax (40 V1R, 0 V2R, uniform, *Procavia capensis*^47^) fall where they do, which in turn is an outcome of V2R’s known biochemistry of signaling via Gαo.^44^ There are three other close cases around the dividing line for having 3 or 4 V2Rs: the horse (3 V2R, uniform AOB, *Equus caballus*,^45^ predicted probability of being uniform 0.504 versus 0.489 of being bipartite), the tammar wallaby (2 V2R, non-segregated Gαo,^48^ *Notamacropus eugenii*) and the red squirrel (11 V2R, but with a regressed caudal AOB,^49^ *Sciurus vulgaris*).

The five-parameter model obtained by combining Axis 1 (V1R and *TRPC2*) and Axis 2 (V2R) was able to predict the three-way classification of the AOB in 56 species (33 without, 14 with a uniform, and 9 with a bipartite AOB) from 11 mammalian orders (Fig. 5b,d, Extended Data Fig. 5a,c and Supplementary Table 13). If Axis 1 is instead trained on all 107 species for which the presence/absence of AOBs is known (rather than just the 56 that happen to be classified, thus avoiding an imbalance due to 58.9% of the 56 species being without AOBs), and Axis 2 on the 23 classified as to AOB zonation, then 55 of the 56 species are correctly predicted (Macro-F1 score = 0.983, 98.2% correct predictions, Multinomial Brier = 0.0931), and all 14 uniform and 9 bipartite cases are recovered, with blind AOB-absent *D. dugon* once again the sole exception (resolved to 56/56 species once *TRPC2* pseudogenization is included; Fig. 5d). But even using only the 56 species, the Brier score (0.1400, Macro-F1 = 0.909) of the modular model is better than models obtained using only phylogeny (0.8816), only phylogeny and OLR (0.5104), only V1R (0.2779), only V2R (0.6113), a 248-parameter, 121-feature model (0.1900) or even a 308-parameter model using all receptors and sequence data (0.1503; Extended Data Fig. 5c). It also performs better than the 121-feature (0.1736) and the 151-feature receptor + sequence (0.1371) models under cross-validated genome-size and BUSCO controls (0.1020 for the modular model), and when restricted to BUSCO ≥ 90% (n = 50) genomes (0.1145, Macro-F1 = 0.945 vs 0.1224, 0.920; the 308-parameter model gives 0.1011 and 0.920; Extended Data Fig. 5c).

The discrete Markov tests of Pagel (1994), performed on the 22 hypotheses, using an exact algorithm,^50^ supported correlated changes on each axis (Fig. 5e, Extended Data Fig. 5b and Supplementary Table 14). Thus, the probability of possessing an AOB is correlated with whether *TRPC2* is intact (LRT = 56.07, P = 1.9 × 10⁻¹¹), with whether 5 or more V1Rs remain intact (LRT = 42.70, P = 1.2 × 10⁻⁸), and with whether *ancV1R* is intact (LRT = 41.14, P = 2.5 × 10⁻⁸). Whether bipartite zonation is present is correlated only with whether 4 or more V2Rs are intact (LRT = 18.07, asymptotic P = 1.2 × 10⁻³, and in 500 parametric Monte Carlo null experiments the 95th percentile LRT is 6.38, compared to 9.49 for χ²₄, giving an empirical false-positive rate of 0.004 at nominal α = 0.05 and Monte Carlo P = 0.0020; with n = 20, P is the same). None of the 3 negative controls show evidence of correlated evolution (OR, P = 0.218; V1R, P = 0.269; OLR, P = 0.233).

No contradictions were found for the 114 mammals from 20 different orders (out of a total of 501 mammals on the tree) that have been studied anatomically (except the well-known case of *L. africana*). Predictions were made for the remaining 387 (221 uniform, 83 absent and 83 bipartite, and none of these were included in the derivation or testing of our rules; Fig. 5f, g, Extended Data Fig. 5e and Supplementary Table 15). Among other predictions, the true seals *Mirounga angustirostris* and *Neomonachus schauinslandi* (and probably also the grey seal *Halichoerus grypus*)^51^ should lack an AOB (probabilities of being absent: 0.983, 0.942 and 0.730, respectively), as should otters (*Lutra lutra* and *Enhydra lutris nereis*; probability of absence = 0.898) and the fossa (*Cryptoprocta ferox*; probability of absence = 0.872),^7^ whereas the walrus (*Odobenus rosmarus divergens*) should possess a uniform one (probability of presence of uniform: 0.905), and the Tasmanian devil (*Sarcophilus harrisii*) is predicted to have a bipartite AOB (probability of presence of bipartite: 0.935).

## Discussion

Our findings show that across 450 million years of vertebrate evolution, complex parts of brain anatomy can be predicted directly from genome sequences when predictive models are matched to the receptor and transduction genes wiring each sensory circuit. In mammals, intact OR gene counts track olfactory bulb endocast volume and the number of bony ethmoturbinals inside the nasal cavity, and the same receptor family scales with primary lamellae inside the olfactory rosettes of ray-finned fishes. After ancient OR depletion in sharks and other cartilaginous fishes, lamellar counts can still be transferred using the microvillous V2R/Gαo/TRPC2 pathway. In mammals, AOB retention across at least eight independent losses is predicted by intact V1R counts paired with *TRPC2* integrity, while intact V2R counts separate bipartite from uniform AOB zonation.

Our finding of such modular organization allows a simple (1–5 parameters) model to perform well on other orders and other clades and even across deep phylogenetic divides, while a 121–308 dimension genomic model does not. The large number of correlated dimensions enables the genomic model to learn the non-target subfamilies that happen to co-vary with the target subfamilies within some clade. When we encounter a different radiation in which the correlation does not hold (or even reverses, as in the harbor seal and Steller sea lion), the genomic model’s predictions are reversed as well. This also happens when we look at other clades, for example, sharks. Such models do not extend beyond neuroanatomical predictions: for a set of 8 general ecological and life history factors, we do not improve the prediction from phylogeny by adding counts of intact chemoreceptor genes.

The failures of some of these models in their predictions are also revealing. Sharks, for example, are predicted by the teleost OR equation to have far fewer lamellae than they actually do, because they shifted to V2Rs on microvillous neurons and have developed pleated secondary olfactory lamellae. *H. sapiens*, *T. manatus* and *P. vitulina* are misclassified from their V1Rs alone because they have lost intact *TRPC2* (with human V1Rs instead expressed in the main olfactory epithelium)^34,35^. Other edge cases mark transitional states: *Aotus nancymaae* retains 11 V1Rs and intact *TRPC2* (predicted AOB present with probability 0.97) despite the early inactivation of *ancV1R*,^7^ and horses come close to losing their V2Rs.^45^ Some of the fishes with smooth olfactory epithelium, like the pipefishes with few ORs, and others with many ORs, like some amphibious fishes, also do not conform to the models. And although birds have olfactory bulbs, these do not scale with OR number, while *L. africana*, which has a VNO, has no AOB and is a known exception.^43^ In such lineages, anatomical divergence likely reflects regulatory rewiring during neurodevelopment rather than receptor gene counts alone.^12,15,52^

None of the remaining 387 mammals (from our 501-mammal tree) were included in either fitting or testing the models, so they stand as a set of 387 predictions of anatomy. For example, we could look at the anatomy of *Halichoerus grypus*, *Mirounga angustirostris*, *Neomonachus schauinslandi*, *Lutra lutra*, *Enhydra lutris*, *Cryptoprocta ferox*, *Odobenus rosmarus* and *Sarcophilus harrisii* (plus AOB zonation in *Ornithorhynchus anatinus*) to test predictions based on their genomes. For most vertebrate species, direct anatomical or experimental measurement of organs will remain out of reach, so this is where genome-based predictive models will have their greatest value. Our findings show that achieving reliable predictions across deep divergences depends less on training huge models on ever larger feature sets, and rather on identifying the specific subsets of genomic features that link to a given phenotype.

## Methods

### Intact chemoreceptor feature panel and quality controls

Using 2,209 vertebrate genomes and their associated chemoreceptor annotations and protein sequence alignments, and assembly information,^1^ as well as a consensus 1,987 species tree of vertebrates,^16^ we first removed, for all predictor variables, any data in the ambiguous/contig-edge/truncated/non-seven-transmembrane/genome-size/contiguity/redundant-total/raw-pseudogene columns. That left us with 121 columns describing chemoreceptors (30 that summarized, for each family, the number, proportion and diversity of genes, and 91 for different types of intact, seven-transmembrane, chemoreceptors). For predictors of the overall chemoreceptor repertoire, we also added 30 columns describing within-animal amino acid diversity of intact chemoreceptors and 512 columns, in bins, of random signed projections of frequencies of intact seven-transmembrane amino acids (all 100% intact). There were also seven columns for pseudogene proportions, which, along with genome size (on a log10 scale) and BUSCO genome completeness, were only used when explicitly asked for. At no step in the process of cross-validating (SEED = 20261224), across both outer and inner loops of cross-validation, were there any assembly-related predictors or leaks of information between training and testing, and all scaling was done using only the training data. A complete feature audit is provided in Supplementary Table 1 and the accompanying GitHub repository to the manuscript.

### General ecological and life-history benchmark

We tested whether intact chemoreceptor repertoires could predict 8 broader ecological and life-history traits (diet, habitat, mammalian foraging stratum and activity pattern, fish salinity and depth, adult body mass, and maximum longevity) across 1,829 held-out records from 339 different genera (and 86 orders)^1,53,54^ using the information from the 121 types of intact receptors, and from the intact receptors plus the sequences of their genes. Because the characteristics in question were often the same for all members of a genus, we took each genus in turn, and used information from the other genera to predict it. Where the characteristic took discrete values (e.g. diet) we computed negative log-likelihood (floored at 10⁻⁶). Where it took a continuous range of values (e.g. adult mass) we squared and scaled the difference between prediction and truth. We compared how well the predictions were made using just the receptors (or receptors plus sequences) to how well they were made just by knowing what other animals were closely related, and also to how well the predictions were made by knowing relationships and genome size and BUSCO completeness. All the animals for which we could say something about their relationships were included in one analysis, and just those with at least 85% of BUSCO genes present in another; uncertainty was assessed with 50,000 paired bootstraps, clustered by genus and by order.

### Quantitative organ scaling and two-part phylogenetic hurdle models

For five of our quantitative measures of vertebrate olfaction, we only used data for species located on our trees. These are: numbers of ray-finned fish’s primary lamellae^10^ (for 98 species in 34 orders, 11 with exactly zero lamellae; ln(1+number) used), volumes of birds’ olfactory bulbs^17^ (38 species, 12 orders; log10(olfactory bulb volume) against log10(brain volume)), volumes of olfactory bulbs (mostly from primates) in mammals^18^ (25 species, 3 orders, log volumes of bulb and whole brain provided), volumes of mammalian olfactory bulbs in endocasts^11^ (48 species, 24 orders; log10(endocast volume) vs log10(occipital condyle width); we could also include 2 more with a good match to a subspecies, and exclude 9 others where the published data in Excel had been corrupted by dates, giving 50 in all), and the number of mammalian ethmoturbinals reported by Christmas et al.^12^ (59 species, 12 orders, 11 toothed whales with none; we have body masses as adults for 54 of these (from AnAge^54^), also 9 with none, all toothed whales). We ignored, in our main analyses, any data for species not on the consensus trees (5 for mammalian turbinals, 2 for fish lamellae, 1 for avian bulbs), as the zero covariance off the diagonal implies they are branches 586 million years old at the base of the tree.

Among the possibilities we tried as predictors were simple allometric and phylogenetic+allometric baselines (size via OLS, or phylogeny and size by PGLS with REML-λ^19^); several sparse PGLS (again with REML-λ) models based on various mechanistic ideas (e.g., intact ORs only, total OLRs only, intact ORs and OLRs, intact members of all four olfactory receptor families, and log-ratios of centered OLRs); ridge and elastic-net phylogenetic regressions chosen by cross-validation, first with 30 predictors and then again using all 97 predictors; and Gaussian process phylogenetic regressions with a kernel built from 40, and then 156, receptor-plus-sequence features. In all cases, the test data included no members of the genera used for training, whether those genera were designated ahead of time or left out by LOGO (leave one genus out) and LOOO (leave one order out) cross-validation schemes. REML-λ values and other hyperparameters were also estimated by cross-validation, but always within the training data. Some traits (for ray-finned fishes, the number of primary lamellae, and for mammals, of ethmoturbinals) were zero for many taxa. For these, we modeled the probability of being positive phylogenetically, and the (log) expectation given that it is positive, also phylogenetically, and then used the resulting phylogenetic hurdle model to make calibrated predictions with 90% intervals (bounded below at zero). As checks on our methods, we considered only taxa with ≥85% BUSCOs (and ≥90%), added genome size and BUSCOs as predictors, counted only complete seven-transmembrane proteins as ORs and OLRs, used the fraction of pseudogenes as a predictor, dropped two influential endocasts (*Phoca vitulina* and *Loxodonta africana*), and removed the zeros for toothed whales. We also explored, phylogenetically (PGLS with REML-λ), the relationships between certain ecological/anatomical contrasts (for example, fish salinity and depth, bird lifestyles and mammalian arboreality, aquaticity and nocturnality) and our anatomical measurements, both within and between orders.

### Chondrichthyes phylogenetic regime shifts and cross-clade transfer

For the Chondrichthyes we explored 11 ways (ln(1 + number of ORs), ln(1 + V2Rs), ln(1 + OLRs), log OR/V2R, logit proportion ORs, logit proportion V2Rs, centered log-ratio OR, centered log-ratio V2R, arcsin(√[V2R/(OR + V2R)]), proportion V2Rs, and V2R/(OR + V2R)) of measuring how different they were in their receptor repertoires. We evaluated 9 different data subsets (all animals with a place on the tree; those with at least 85% of BUSCO genes found (1,317 animals, including 9 chondrichthyans); at least 90% (1,092 animals, 7 chondrichthyans); aquatic gnathostomes with 85% or more BUSCOs (422 animals, 9 chondrichthyans); and the last of these plus, one at a time, controlling for log10 genome size, completeness of BUSCOs found, and quality of the genome assembly). For each way of measuring, and each set of data, we compared Chondrichthyes to the other classes of vertebrates (using exact REML with Pagel’s lambda, and PGLS, with Holm’s correction), tested for stem shifts leading to Chondrichthyes (with likelihood ratio tests under pure BM, λ = 1.0), estimated lambda with ML, fit a two-optimum OU model, an OU model plus a tip-nugget effect, and compared the results with 5,000 samples taken from the BM and OU models’ estimated exact sampling distributions. We also compared the rates of evolution (using REML BM, variance=σ²_BM) in the 877 amniotes and 413 actinopterygians with BUSCO≥85%.

To test whether we could predict shark olfactory lamellar counts from ray-finned fish, we used 97 tree-mapped ray-finned fish (Actinopterygii, 33 orders, 84 with ≥85% BUSCO in 30 orders) to construct the zero-proxy REML-λ and phylogenetic ridge PGLS models, tested these models on the ray-finned fish data (using leave-one-out with 10,000 order-cluster bootstraps) and then made predictions for all six sharks (all tree-mapped, 85.8–94.3% BUSCO) whose olfactory lamellae have been described.^20,24,25^ An analogous analysis used non-focal shark orders in training the models. Olfactory receptor distributions are given for the dogfish *Scyliorhinus canicula*,^23^ factors for the increase of secondary olfactory lamellar surface area are provided for 14 chondrichthyans,^24^ the degree of convergence of olfactory receptor inputs^25,26^ and the olfactory bulb mass for the great white shark.^27,28^ In all cases where sharks are compared with teleosts in the main figures, both are tree-mapped and ≥90% BUSCO.

### Mammalian AOB curation, pathway genomics, and correlated evolution

From the primary literature we obtained 118 reports (114 of which could be placed on the tree and span 20 orders) of AOB in specific species (or direct synonyms, or conspecific subspecies; none were merely reported for the genus) of mammals.^2,3,8,9,29–31,36–39,41–49,55–61^ Some (34) were reported as lacking the AOB (but not the main bulb), others (6, all adult toothed whales) as lacking the entire bulb, some (14, on the tree in 5 orders) were reported as having a uniform AOB based on immunohistochemical detection of Gαi2 in glomeruli, some (9, 4 orders) as having a bipartite AOB with Gαi2 in rostral glomeruli and Gαo in caudal glomeruli, and the rest (51) were simply reported as having an AOB. Separately, from other primary literature, we gathered reports (all from studies that sequenced DNA) of the status of the ORFs of *TRPC2* (82 reports of an intact ORF, 62 of a pseudogene, and 9 of unknown status) and *ancV1R* (85 intact, 55 pseudogene, 13 unknown) for 153 mammalian species.^4–7,31–33,61–63^

For *in silico* verification of *D. dugon TRPC2*, we extracted the syntenic 50,001-bp *XNDC1N*/*TRPC2* locus from chromosome 8 (GCA_030035585.1, CM057467.1:75,810,000–75,860,000; 0 assembly gaps) and aligned all 22 coding exons against intact *L. africana* (GCF_030014295.1, NC_087348.1, XP_064144687.1) and *T. manatus* (GCF_000243295.1, NW_004444024.1), confirming a shared sirenian 26-bp exon 15 deletion (75,841,374–75,841,548; premature stops at exon 15 codon 58 and exon 16 codons 61 and 72), a shared exon 9 GT-to-AT splice-donor change (75,831,182–75,831,183), dugong-specific exon 11 +1 bp/-4 bp frameshifts with five premature stops (75,833,316–75,833,493), an exon 14 GT-to-AT donor change (75,838,524– 75,838,525), and an exon 22 nonsense mutation (CGA to TGA at 75,851,619), and scored *s* = -1 in the unchanged Sirenia-withheld LOOO model without retraining.

For binary AOB, using LOOO (n = 19 orders) and LOCO (n = 26 separate clades) methods to leave out one group at a time, 10 different tests were performed, each with 50,000 pairs of cluster bootstraps for ΔBrier and ΔLogLoss. One of the models was based on a logistic regression (three parameters) against ln(1 + V1R) and whether *TRPC2* is pseudogenized (-1), unverified (0) or intact (+1). The other models were fit via Laplace approximations to phylogenetic logistic regressions (with phylogeny, OR + phylogeny, all OLRs + phylogeny, all 121 intact chemoreceptors + phylogeny and all 151 intact receptors and sequences + phylogeny), with kernel parameters (including weights on genome size and BUSCOs, where relevant) optimized using inner cross-validation. To disentangle V1R and OR effects, phylogenetic logistic mixed-effects models were applied (Wald’s z and 2Δlog Z of the profile Laplace log-Bayes factor), as well as joint ML-λ PGLS.

The 3-state versions (absent/uniform/bipartite) were tested for 56 species from 11 orders, both by leaving one order at a time out of the 56 species in the LOOO analysis, and by the LOOO approach split in two, with one axis (1) leaving out one order at a time from the 107 species (less the omitted order) selected to train it, and the other axis (2) doing the same for the 23 species (less omitted order) used to train it, and combining the results (P(absent) = 1 - p₁; P(uniform) = p₁(1 - p₂); P(bipartite) = p₁p₂). The pure zonation models were also tested for 22 species (excluding *Echinops telfairi*) and 20 species (excluding all three borderline cases). Pagel’s (1994)^50^ LRT for discrete four-state continuous-time Markov models, comparing a four-parameter (independent) with an eight-parameter (dependent) version, was used to test 22 hypotheses (with both uniform and FitzJohn priors for the root state) for the 23 and 20 species zonation analyses, and a null distribution generated for each hypothesis by B = 500 parametric simulations of data sets drawn from the fitted independent four-rate model. All species (n = 387) for which the histology was unknown but that were included in the 501-mammal tree-placed atlas, were kept aside as predictions to be made, and not used to train or evaluate the models. All matched pairs in the main figures required placement in a tree, and a BUSCO score ≥90%.

## Data availability

Primary chemoreceptor gene annotations, protein alignments, and the vertebrate species tree are publicly available from Policarpo et al.^1,16^ Quantitative anatomical measurements derive from Policarpo et al.,^10^ Corfield et al.,^17^ Heritage,^18^ Christmas et al.,^12^ Martinez et al.,^11^ and Ferrando et al.^20,24^ Ecological and life-history records derive from Policarpo et al.,^1^ EltonTraits,^53^ and AnAge.^54^ All curated comparative tables (mammal_aob_curated.csv, pathway_genes_curated.csv, discordant_literature_validation.csv, chondrichthyes_anatomy_curated.csv), intact receptor feature audits, cross-validated species predictions, and the 22-exon in silico D. dugon TRPC2 audit (GCA_030035585.1, chromosome 8 CM057467.1, compared against L. africana GCF_030014295.1 / XP_064144687.1 and T. manatus GCF_000243295.1 / NW_004444024.1), and separate prospective predictions (mammal_501_aob_atlas.csv) are provided in Supplementary Tables 1–15 and at https://github.com/aturocks/olfaction-g2p. No new animal material was collected.

## Code availability

All reproducible Python pipelines for intact receptor feature extraction, vertebrate organ scaling, aquatic phylogenetic shift and cross-clade transfer modeling, mammalian AOB curation and correlated-evolution calibration, in silico TRPC2 locus verification, automated cross-module verification, Supplementary Table generation, and publication figure rendering are available at https://github.com/aturocks/olfaction-g2p with deterministic random seeds (SEED = 20261224).

## AI Disclosure

The authors used AI (Google Gemini) for two purposes: figure formatting and stylistic assistance to showcase the data in the clearest possible manner to the reader, and literature/code review. All papers cited in the article are independently verified by the author.

## Acknowledgements

We would like to thank G. Ganguly and K. Pal for reviewing the manuscript and providing valuable input on figure visualizations and formatting. We did not receive any external funding for pursuing this study.

## Author contributions

A.P. conceived and designed the analysis, models and study objectives. R.P. assisted with the computational analysis.

## Additional information

Further information and requests can be made to the lead author, Atreyo Pal.

---

**Extended Data Fig. 1.**
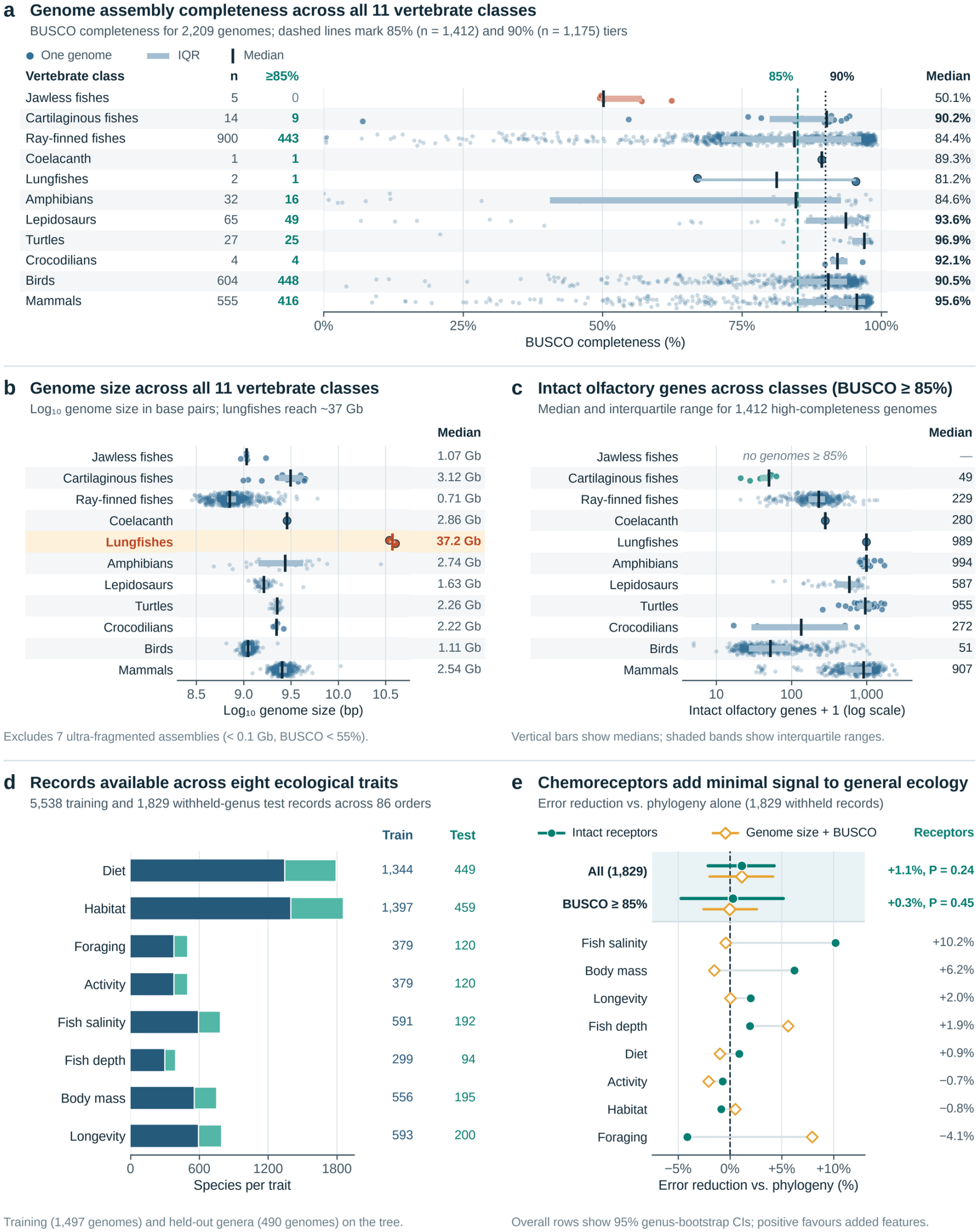
Assembly completeness, genome size, intact counts, and eight-trait ecological audit. **a**, The distribution of BUSCO scores for genome assemblies of the 2,209 genomes in our database, grouped by the 11 classes of vertebrates. Each point represents a single genome, the colored boxes are the interquartile ranges and the vertical black lines indicate the median. Vertical dashed and dotted lines mark the ≥85% (n = 1,412) and ≥90% (n = 1,175) BUSCO completeness thresholds. **b**, The same, but for the logarithm (base 10) of genome size in base pairs; the medians for each class are labeled and shown in gigabases. The largest genomes, of the lungfishes, are 37.2 Gb. **c**, The total number of intact olfactory genes found in genomes with BUSCO scores above 85% (n = 1,412; note that five of the jawless fishes had BUSCO scores below 85%). **d**, For the 86 orders of vertebrates represented, the number of records used to train the models (5,538) and the number from genera not included in the training data and hence used to test them (1,829). The records described eight general ecological and life history traits. **e**, Compared to simply using the phylogeny, how much better were the models at predicting ecological traits from intact chemoreceptors versus from genome size plus BUSCO across the 1,829 test records (+1.1%, P = 0.24), for those with BUSCO above 85% (+0.3%; P = 0.45), and for each of the eight traits.

**Extended Data Fig. 2.**
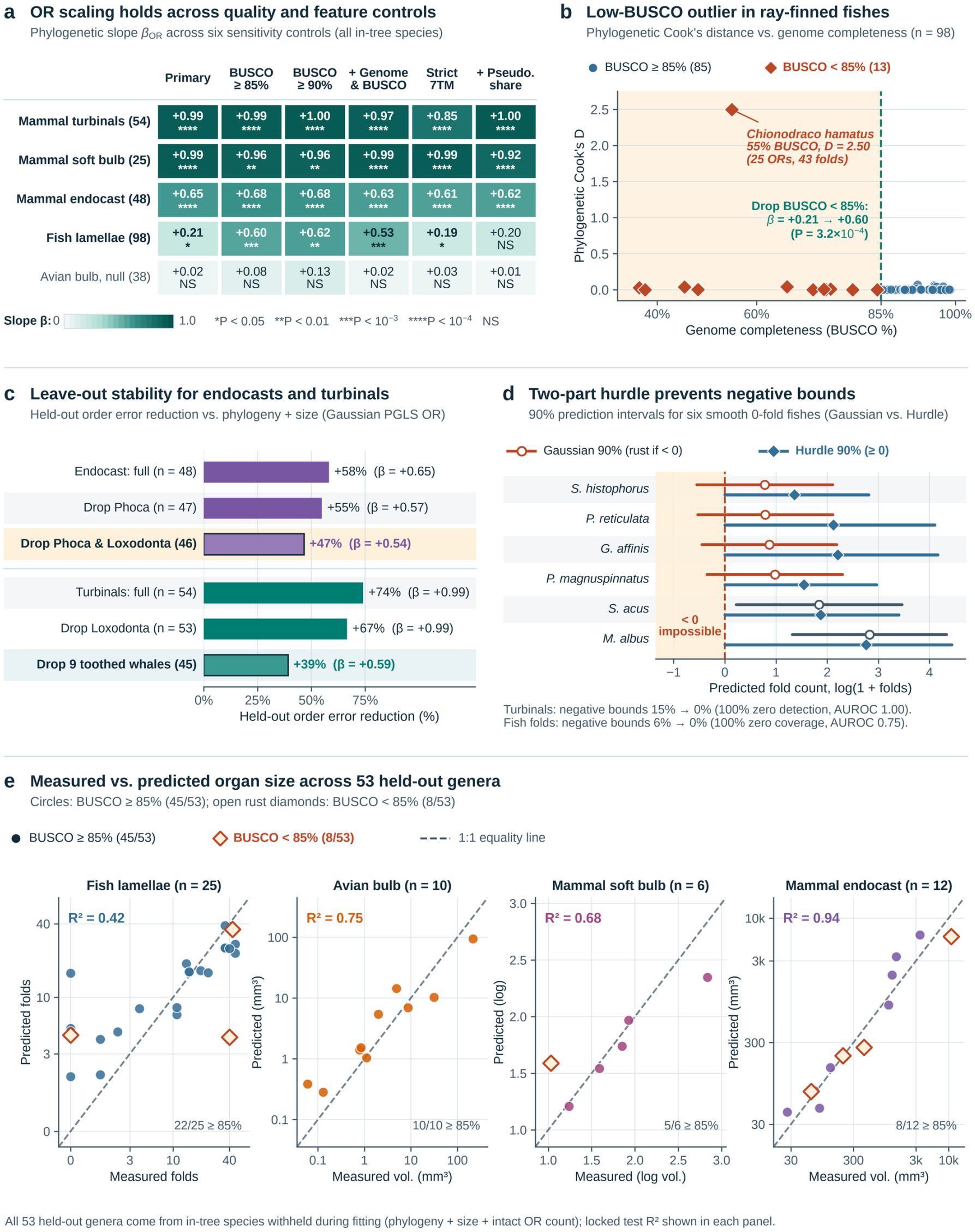
Organ-scaling confound controls, fish outlier audit, hurdle bounds, and 53 held-out genera. **a**, Heat-table for the phylogenetic OR slope (β_OR) in the regressions of each of the five organ sizes on the six different controls (using the primary tree, BUSCO score ≥85%, BUSCO score ≥90%, genome size and BUSCO score, a strict count of seven-transmembrane G-protein-coupled receptors, and the proportion that are pseudogenes). **b**, Plot of phylogenetic Cook’s distance against BUSCO score (98 species of actinopterygian fish) showing the very incomplete (BUSCO = 55%) Antarctic icefish *Chionodraco hamatus* (Cook’s D = 2.50). With this and other incomplete (BUSCO <85%) genomes excluded, the slope for fishes becomes β_OR = 0.60 (versus 0.21, P = 3.2 × 10⁻⁴). **c**, Held-out-order error reduction stability (58% for mammalian endocasts, 74% for body-mass-adjusted ethmoturbinals) after dropping influential taxa (47% for endocasts without harbor seal *Phoca* and elephant *Loxodonta*, β_OR = 0.54; 39% for ethmoturbinals without nine toothed whales, β_OR = 0.59). **d**, The 90% prediction intervals for held-out values of smooth zero-fold organs in six species of fish, demonstrating how the two-part model avoids giving negative predictions (which cannot be zero-fold organs; 0% versus 6% in fish, and 0% versus 15% in ethmoturbinals). **e**, Comparison of actual and predicted organ sizes (the 53 held-out values, 45 BUSCO ≥85% and 8 BUSCO <85%).

**Extended Data Fig. 3.**
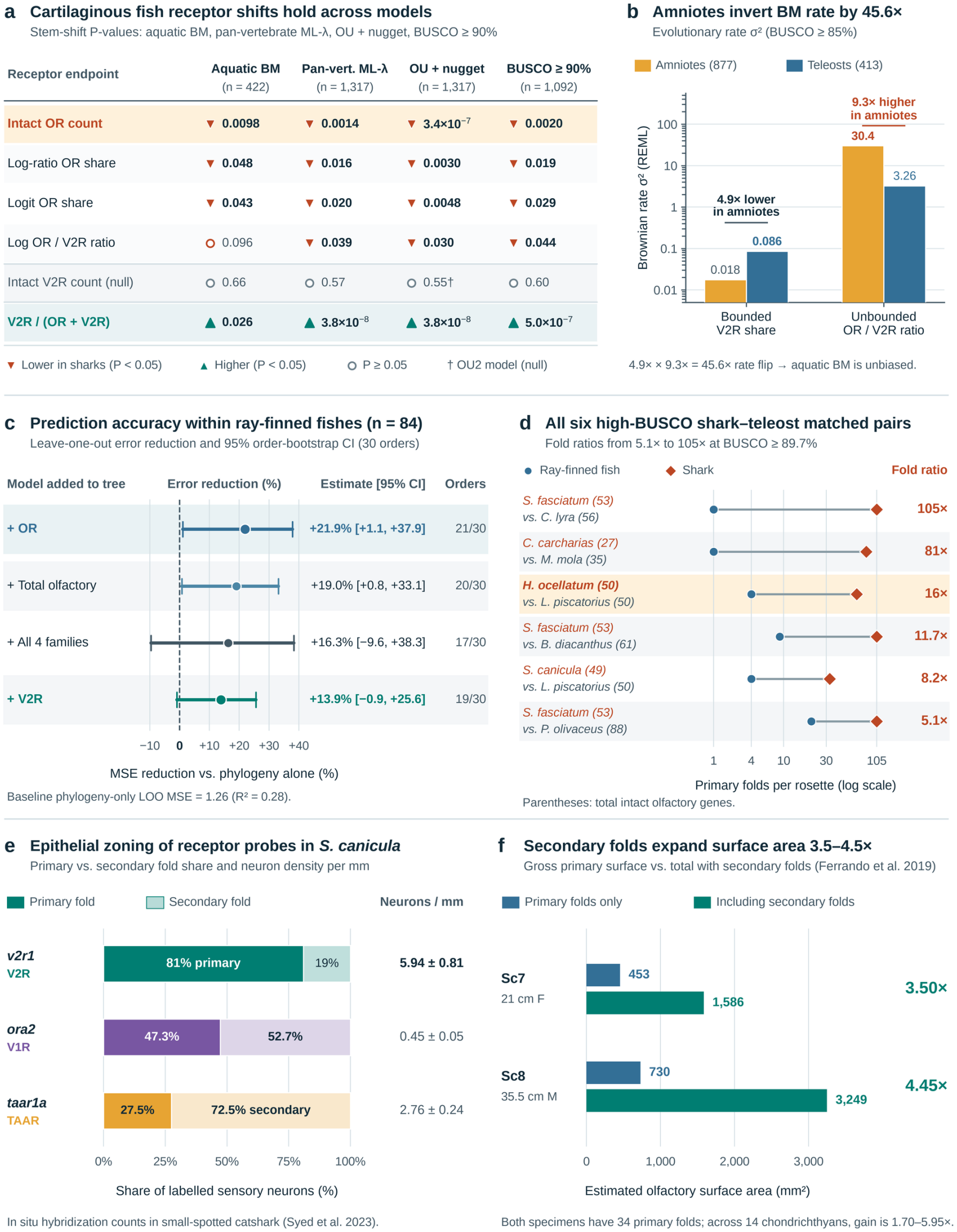
Chondrichthyes shift sensitivity, variance inversion, teleost bootstraps, and shark histology. **a**, The results of stem-shift analyses for the six plain-scale V2R and OR endpoints, and four different models of phylogeny (aquatic BM, pan-vertebrate ML-λ, OU with nugget effect, ≥90% BUSCO) on the cartilaginous fishes, all demonstrating that V2Rs are not present in higher numbers than in other vertebrates, but ORs are much reduced. **b**, The evolutionary rates (σ², using REML) under a BM model for V2Rs in amniotes (n = 877) and teleosts (n = 413) (≥85% BUSCO). The 45.6-fold inversion reflects a 4.9-fold lower BM rate for bounded V2R share in amniotes versus a 9.3-fold higher BM rate for unbounded OR/V2R ratio. **c**, The percentage reduction in error in leave-one-out cross-validation, along with 95% order-cluster bootstrap intervals, for 84 high-BUSCO teleosts across 30 orders (ORs +21.9% [+1.1% to +37.9%], V2Rs +13.9% [-0.9% to +25.6%]). **d**, The fold difference between the six shark/teleost pairs (all ≥89.7% BUSCO) that were matched closely (5.1-fold to 105-fold). **e**, The proportion of V2R/V1R/TAAR-expressing neurons found in the primary/secondary olfactory epithelium in the lesser spotted dogfish *Scyliorhinus canicula* (*v2r1* 81% primary, *ora2* 47.3% primary, *taar1a* 72.5% secondary) and their density. **f**, Gross primary versus total secondary-folded olfactory epithelial surface area in two *S. canicula* specimens (total-to-primary ratio: Sc7, 3.50-fold; Sc8, 4.45-fold).

**Extended Data Fig. 4.**
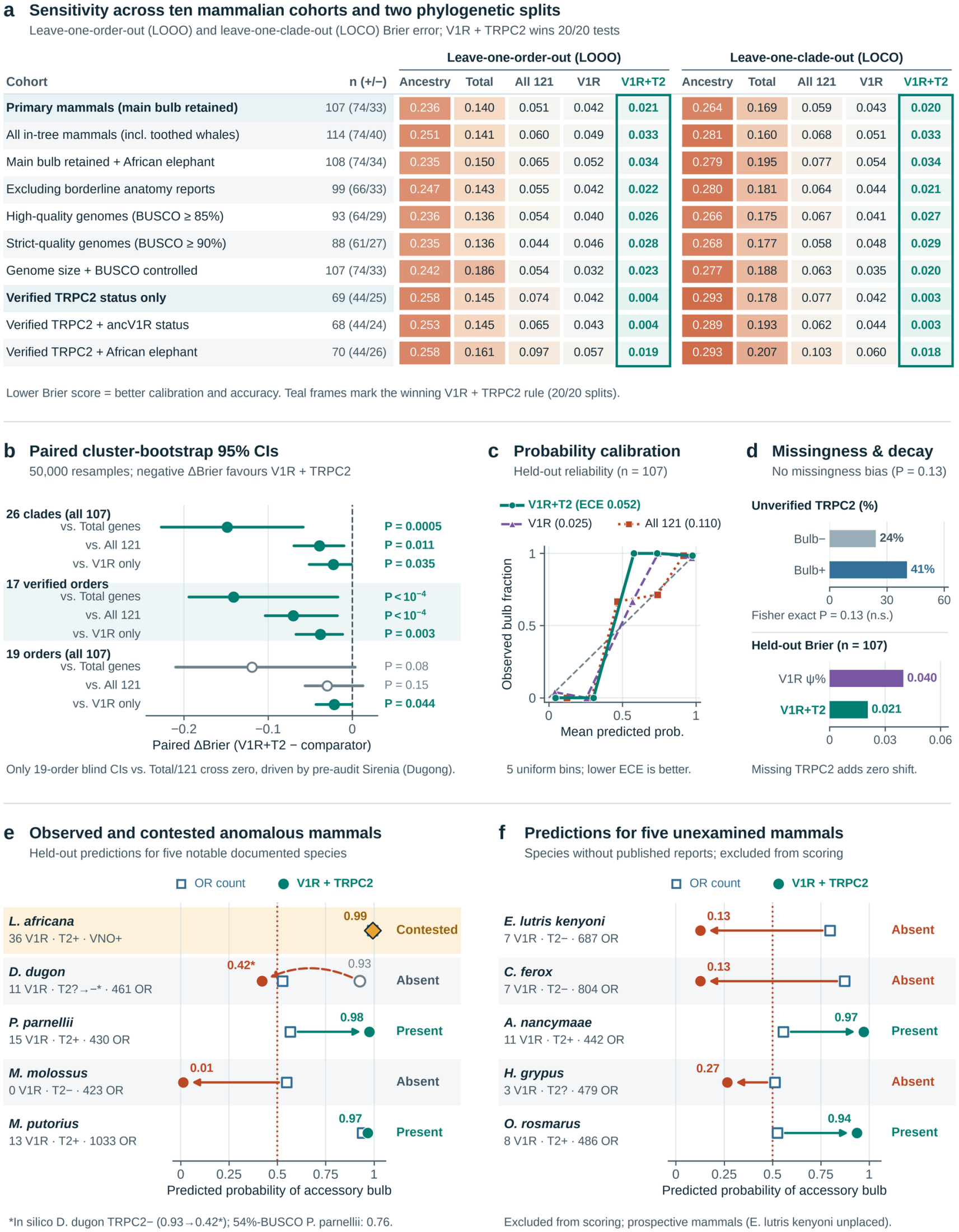
Binary AOB sensitivity table, cluster bootstraps, calibration, and discordant mammals. **a**, Brier scores from the ten-cohort, two-split (leave-one-order-out and leave-one-clade-out) experiment, for various subsets of the data (ancestry, total olfactory genes, all 121 receptors, V1R only, and V1R + *TRPC2*). The teal boxes show V1R+*TRPC2* as the best scoring model in all 20/20 cases (scores from 0.003 to 0.034). **b**, 95% confidence intervals, from paired 50,000-draw bootstrap (by cluster) of the difference (Δ) in Brier scores, for 26 clades, 17 orders for which we verified *TRPC2*, and all 19 orders (adding Dasyuromorphia and Pholidota, plus pre-audit *Dugong dugon* within Sirenia). **c**, Calibration of predictions (in 5 bins) across 107 cases. V1R+*TRPC2* has an expected calibration error of 0.052, V1R alone 0.025, and all 121 receptors 0.110. **d**, Control checks confirming that our unknown *TRPC2* status (unknown for 24% of animals without accessory bulb, but 41% with; Fisher P = 0.13) and the proportion of V1R that are pseudogenes (giving Brier scores of 0.040 vs 0.021) are not unduly affecting the results. **e**, Predictions (based on number of ORs and V1R+*TRPC2*) for five cases of observed or disputed anomalies (*Loxodonta africana*, *Dugong dugon* shifting from 0.93 blind to 0.42* after *in silico TRPC2* validation, *Pteronotus parnellii*, *Molossus molossus*, *Mustela putorius*). **f**, Predictions for five cases for which we are not aware of any published report of an accessory bulb (*Enhydra lutris kenyoni*, *Cryptoprocta ferox*, *Aotus nancymaae*, *Halichoerus grypus*, *Odobenus rosmarus*). These are not included in our accuracy calculations.

**Extended Data Fig. 5.**
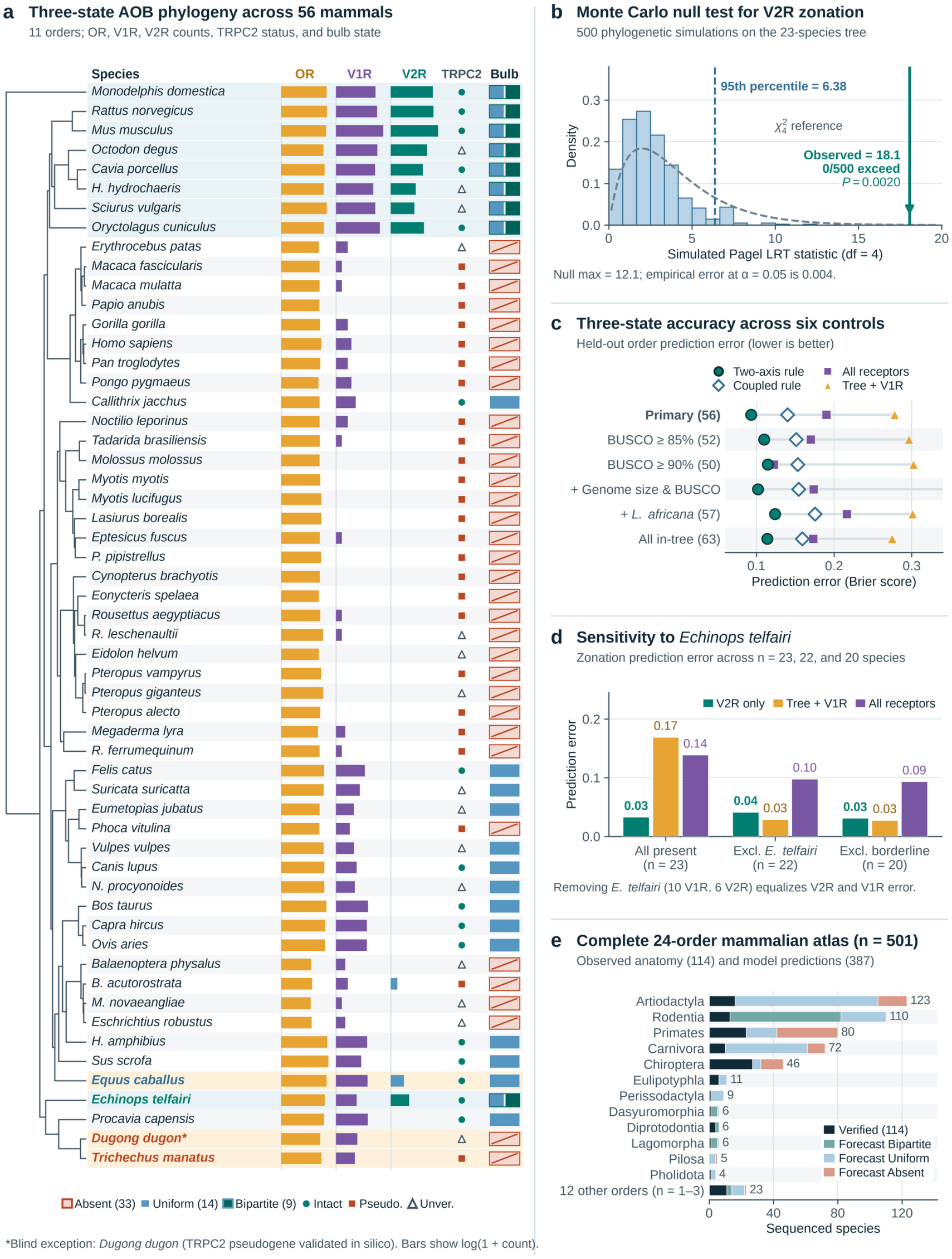
Three-state mammalian phylogeny, Monte Carlo null, controls, *Echinops* audit, and 24-order atlas. **a**, Pruned phylogenetic tree of 56 mammals (11 orders) with three known states, alongside log(1+count) bars for OR, V1R and V2R, the status of the *TRPC2* gene (intact or pseudogene, or not determined), and whether an accessory olfactory bulb is absent, uniformly developed or bipartite. *Equus caballus* (the horse), *Echinops telfairi* (the lesser hedgehog tenrec), *Trichechus manatus* (the West Indian manatee) and the outlier, *Dugong dugon*, are shown. **b**, Parametric Markov null distribution testing whether bipartite AOB zonation and having at least 4 intact V2Rs coevolve. The statistic shown (18.1) was obtained for the 23 AOB-present mammals, compared to 500 simulated nulls (95th percentile 6.38) and χ²₄ (empirical false-positive rate of 0.004 at nominal α = 0.05, Monte Carlo P = 0.0020, since none of the 500 simulated cases exceeded 18.1). **c**, The held-out-order three-state Brier error for various criteria used in the analyses (primary, n=56; only BUSCO≥85%; only BUSCO≥90%; adding genome size; adding *Loxodonta africana*; all 63 in-tree mammals) for which the two-axis rule performs best. **d**, Sensitivity to *Echinops telfairi* (10 V1Rs, 6 V2Rs) comparing V2R only, phylogeny + V1R, and all receptors across n = 23, 22, and 20 mammals. **e**, All 24 orders and 501 mammals with a sequenced genome, with observed anatomy (n=114) and predicted anatomy (n=387; zero overlap with observed species).

## References

1. Policarpo, M., Baldwin, M. W., Casane, D. & Salzburger, W. Diversity and evolution of the vertebrate chemoreceptor gene repertoire. Nat. Commun. 15, 1421 (2024). 10.1038/s41467-024-45500-y

2. Meisami, E., Mikhail, L., Baim, D. & Bhatnagar, K. P. Human olfactory bulb: aging of glomeruli and mitral cells and a search for the accessory olfactory bulb. Ann. N. Y. Acad. Sci. 855, 708–715 (1998). 10.1111/j.1749-6632.1998.tb10649.x

3. Mackay-Sim, A., Duvall, D. & Graves, B. M. The West Indian manatee (*Trichechus manatus*) lacks a vomeronasal organ. Brain Behav. Evol. 27, 186–194 (1985). 10.1159/000118729

4. Liman, E. R. & Innan, H. Relaxed selective pressure on an essential component of pheromone transduction in primate evolution. Proc. Natl Acad. Sci. USA 100, 3328–3332 (2003). 10.1073/pnas.0636123100

5. Zhang, J. & Webb, D. M. Evolutionary deterioration of the vomeronasal pheromone transduction pathway in catarrhine primates. Proc. Natl Acad. Sci. USA 100, 8337–8341 (2003). 10.1073/pnas.1331721100

6. Hecker, N., Lächele, U., Stuckas, H., Giere, P. & Hiller, M. Convergent vomeronasal system reduction in mammals coincides with convergent losses of calcium signalling and odorant-degrading genes. Mol. Ecol. 28, 3656–3668 (2019). 10.1111/mec.15180

7. Zhang, Z. & Nikaido, M. Inactivation of ancV1R as a predictive signature for the loss of vomeronasal system in mammals. Genome Biol. Evol. 12, 766–778 (2020). 10.1093/gbe/evaa082

8. Kondoh, D. et al. The vomeronasal system of the Steller sea lion. J. Anat. 247, 910–923 (2025). 10.1111/joa.14274

9. Kondoh, D. et al. The vomeronasal organ and incisive duct of harbor seals are modified to secrete acidic mucus into the nasal cavity. Sci. Rep. 14, 11779 (2024). 10.1038/s41598-024-62711-x

10. Policarpo, M. et al. Coevolution of the olfactory organ and its receptor repertoire in ray-finned fishes. BMC Biol. 20, 195 (2022). 10.1186/s12915-022-01397-x

11. Martinez, Q., et al. The olfactory bulb endocast as a proxy for mammalian olfaction. Proc. Natl Acad. Sci. USA 122, e2510575122 (2025). 10.1073/pnas.2510575122

12. Christmas, M. J. et al. Evolutionary constraint and innovation across hundreds of placental mammals. Science 380, eabn3943 (2023). 10.1126/science.abn3943

13. Bird, D. J. et al. Olfaction written in bone: cribriform plate size parallels olfactory receptor gene repertoires in Mammalia. Proc. R. Soc. B 285, 20180100 (2018). 10.1098/rspb.2018.0100

14. Kowalczyk, A. et al. RERconverge: an R package for associating evolutionary rates with convergent traits. Bioinformatics 35, 4815–4817 (2019). 10.1093/bioinformatics/btz468

15. Kaplow, I. M. et al. Relating enhancer genetic variation across mammals to complex phenotypes using machine learning. Science 380, eabm7993 (2023). 10.1126/science.abm7993

16. Policarpo, M. Vertebrates species trees. Figshare https://figshare.com/articles/dataset/Vertebrates_species_trees/22736555 (2023).

17. Corfield, J. R. et al. Diversity in olfactory bulb size in birds reflects allometry, ecology, and phylogeny. Front. Neuroanat. 9, 102 (2015). 10.3389/fnana.2015.00102

18. Heritage, S. Modeling olfactory bulb evolution through primate phylogeny. PLoS ONE 9, e113904 (2014). 10.1371/journal.pone.0113904

19. Pagel, M. Inferring the historical patterns of biological evolution. Nature 401, 877–884 (1999). 10.1038/44766

20. Ferrando, S. et al. Clarification of the terminology of the olfactory lamellae in Chondrichthyes. Anat. Rec. 300, 2039–2045 (2017). 10.1002/ar.23632

21. Theisen, B., Zeiske, E. & Breucker, H. Functional morphology of the olfactory organs in the spiny dogfish (*Squalus acanthias* L.) and the small-spotted catshark (*Scyliorhinus canicula* (L.)). Acta Zool. 67, 73–86 (1986). 10.1111/j.1463-6395.1986.tb00851.x

22. Ferrando, S. et al. Immunolocalization of G-protein alpha subunits in the olfactory system of the cartilaginous fish *Scyliorhinus canicula*. Anat. Rec. 292, 1771–1779 (2009). 10.1002/ar.21003

23. Syed, A. S. et al. Ancient and nonuniform loss of olfactory receptor expression renders the shark nose a de facto vomeronasal organ. Mol. Biol. Evol. 40, msad076 (2023). 10.1093/molbev/msad076

24. Ferrando, S. et al. Secondary folds contribute significantly to the total surface area in the olfactory organ of Chondrichthyes. Front. Physiol. 10, 245 (2019). 10.3389/fphys.2019.00245

25. Camilieri-Asch, V. et al. Multimodal imaging and analysis of the neuroanatomical organization of the primary olfactory inputs in the brownbanded bamboo shark, *Chiloscyllium punctatum*. Front. Neuroanat. 14, 560534 (2020). 10.3389/fnana.2020.560534

26. Aicardi, S. et al. The olfactory system of sharks and rays in numbers. Anat. Rec. 309, 797–825 (2024). 10.1002/ar.25537

27. Demski, L. S. & Northcutt, R. G. The brain and cranial nerves of the white shark: an evolutionary perspective. In Great White Sharks: The Biology of Carcharodon carcharias (Academic Press, 1996). 10.1016/B978-012415031-7/50013-6

28. Yopak, K. E., Lisney, T. J. & Collin, S. P. Not all sharks are “swimming noses”: variation in olfactory bulb size in cartilaginous fishes. Brain Struct. Funct. 220, 1127–1143 (2015). 10.1007/s00429-014-0705-0

29. Frahm, H. D. & Bhatnagar, K. P. Comparative morphology of the accessory olfactory bulb in bats. J. Anat. 130, 349–365 (1980).

30. Meisami, E. & Bhatnagar, K. P. Structure and diversity in mammalian accessory olfactory bulb. Microsc. Res. Tech. 43, 476–499 (1998). 10.1002/(SICI)1097-0029(19981215)43:6<476::AID-JEMT2>3.0.CO;2-V

31. Yohe, L. R. et al. *Trpc2* pseudogenization dynamics in bats reveal ancestral vomeronasal signaling, then pervasive loss. Evolution 71, 923–935 (2017). 10.1111/evo.13187

32. Yu, L. et al. Characterization of *TRPC2*, an essential genetic component of VNS chemoreception, provides insights into the evolution of pheromonal olfaction in secondary-adapted marine mammals. Mol. Biol. Evol. 27, 1467–1477 (2010). 10.1093/molbev/msq027

33. Suzuki, H. et al. A single pheromone receptor gene conserved across 400 My of vertebrate evolution. Mol. Biol. Evol. 35, 2928–2939 (2018). 10.1093/molbev/msy186

34. Rodriguez, I., Greer, C. A., Mok, M. Y. & Mombaerts, P. A putative pheromone receptor gene expressed in human olfactory mucosa. Nat. Genet. 26, 18–19 (2000). 10.1038/79124

35. Shirokova, E., Raguse, J. D., Meyerhof, W. & Krautwurst, D. The human vomeronasal type-1 receptor family—detection of volatiles and cAMP signaling in HeLa/Olf cells. FASEB J. 22, 1416–1425 (2008). 10.1096/fj.07-9233com

36. Nakajima, T., Tanioka, Y. & Taniguchi, K. Distribution of protein gene product 9.5-immunopositive and NADPH-diaphorase-positive neurons in the common marmoset (*Callithrix jacchus*) accessory olfactory bulb. J. Vet. Med. Sci. 65, 1307–1311 (2003). 10.1292/jvms.65.1307

37. Turner, B. H., Gupta, K. C. & Mishkin, M. The locus and cytoarchitecture of the projection areas of the olfactory bulb in *Macaca mulatta*. J. Comp. Neurol. 177, 381–396 (1978). 10.1002/cne.901770303

38. Stephan, H., Baron, G. & Frahm, H. D. Comparison of brain structure volumes in Insectivora and Primates. II. Accessory olfactory bulb (AOB). J. Hirnforsch. 23, 575–591 (1982).

39. Bhatnagar, K. P. & Meisami, E. Vomeronasal organ in bats and primates: extremes of structural variability and its phylogenetic implications. Microsc. Res. Tech. 43, 465–475 (1998). 10.1002/(SICI)1097-0029(19981215)43:6<465::AID-JEMT1>3.0.CO;2-1

40. Grus, W. E., Shi, P. & Zhang, J. Largest vertebrate vomeronasal type 1 receptor gene repertoire in the semiaquatic platypus. Mol. Biol. Evol. 24, 2153–2157 (2007). 10.1093/molbev/msm157

41. Switzer, R. C., Johnson, J. I. & Kirsch, J. A. W. Phylogeny through brain traits: relation of lateral olfactory tract fibers to the accessory olfactory formation as a palimpsest of mammalian descent. Brain Behav. Evol. 17, 339–363 (1980). 10.1159/000121808

42. Pirlot, P. & Kamiya, T. Qualitative and quantitative brain morphology in the Sirenian *Dugong dugong* Erxl. Z. Zool. Syst. Evolutionsforsch. 23, 147–155 (1985). 10.1111/j.1439-0469.1985.tb00577.x

43. Ngwenya, A., Patzke, N., Ihunwo, A. O. & Manger, P. R. Organisation and chemical neuroanatomy of the African elephant (*Loxodonta africana*) olfactory bulb. Brain Struct. Funct. 216, 403–416 (2011). 10.1007/s00429-011-0316-y

44. Jia, C. & Halpern, M. Subclasses of vomeronasal receptor neurons: differential expression of G proteins (Giα2 and Goα) and segregated projections to the accessory olfactory bulb. Brain Res. 719, 117–128 (1996). 10.1016/0006-8993(96)00110-2

45. Takigami, S., Mori, Y., Tanioka, Y. & Ichikawa, M. Morphological evidence for two types of mammalian vomeronasal system. Chem. Senses 29, 301–310 (2004). 10.1093/chemse/bjh032

46. Suárez, R., Villalón, A., Künzle, H. & Mpodozis, J. Transposition and intermingling of Gαi2 and Gαo afferences into single vomeronasal glomeruli in the Madagascan lesser tenrec *Echinops telfairi*. PLoS ONE 4, e8005 (2009). 10.1371/journal.pone.0008005

47. Suárez, R., Fernández-Aburto, P., Manger, P. R. & Mpodozis, J. Deterioration of the Gαo vomeronasal pathway in sexually dimorphic mammals. PLoS ONE 6, e26436 (2011). 10.1371/journal.pone.0026436

48. Schneider, N. Y., Fletcher, T. P., Shaw, G. & Renfree, M. B. Goα expression in the vomeronasal organ and olfactory bulb of the tammar wallaby. Chem. Senses 37, 567–577 (2012). 10.1093/chemse/bjs040

49. Arimura, T. et al. Arboreal squirrels have a segregated vomeronasal system with a regressed type 2 receptor (V2R)-domain. J. Comp. Neurol. 534, e70171 (2026). 10.1002/cne.70171

50. Pagel, M. Detecting correlated evolution on phylogenies: a general method for the comparative analysis of discrete characters. Proc. R. Soc. Lond. B 255, 37–45 (1994). 10.1098/rspb.1994.0006

51. Hoeksema, N. et al. Neuroanatomy of the grey seal brain: bringing pinnipeds into the neurobiological study of vocal learning. Phil. Trans. R. Soc. B 376, 20200252 (2021). 10.1098/rstb.2020.0252

52. Pal, A. et al. Resolving the three-dimensional interactome of human accelerated regions during human and chimpanzee neurodevelopment. Cell 188, 1504–1523.e27 (2025). 10.1016/j.cell.2025.01.007

53. Wilman, H. et al. EltonTraits 1.0: Species-level foraging attributes of the world’s birds and mammals. Ecology 95, 2027 (2014). 10.1890/13-1917.1

54. AnAge: The Animal Ageing and Longevity Database. Human Ageing Genomic Resources https://genomics.senescence.info/species/

55. Salazar, I. & Sánchez-Quinteiro, P. The risk of extrapolation in neuroanatomy: the case of the mammalian vomeronasal system. Front. Neuroanat. 3, 22 (2009). 10.3389/neuro.05.022.2009

56. Barrios, A. W., Núñez, G., Sánchez-Quinteiro, P. & Salazar, I. Anatomy, histochemistry, and immunohistochemistry of the olfactory subsystems in mice. Front. Neuroanat. 8, 63 (2014). 10.3389/fnana.2014.00063

57. Kondoh, D. et al. Histological properties of main and accessory olfactory bulbs in the common hippopotamus. Brain Behav. Evol. 90, 224–231 (2017). 10.1159/000479180

58. Kondoh, D., Kawai, Y. K., Watanabe, K. & Muranishi, Y. Artiodactyl livestock species have a uniform vomeronasal system with a vomeronasal type 1 receptor (V1R) pathway. Tissue Cell 77, 101863 (2022). 10.1016/j.tice.2022.101863

59. Park, C. et al. A morphological study of the vomeronasal organ and the accessory olfactory bulb in the Korean roe deer, *Capreolus pygargus*. Acta Histochem. 116, 258–264 (2014). 10.1016/j.acthis.2013.08.003

60. Itakura, R. et al. The vomeronasal system of the Japanese raccoon dog, *Nyctereutes viverrinus*. Anat. Rec. (2026). 10.1002/ar.70237

61. Kishida, T., Thewissen, J. G. M., Hayakawa, T., Imai, H. & Agata, K. Aquatic adaptation and the evolution of smell and taste in whales. Zool. Lett. 1, 9 (2015). 10.1186/s40851-014-0002-z

62. Young, J. M., Massa, H. F., Hsu, L. & Trask, B. J. Extreme variability among mammalian V1R gene families. Genome Res. 20, 10–18 (2010). 10.1101/gr.098913.109

63. Zhao, H., Xu, D., Zhang, S. & Zhang, J. Widespread losses of vomeronasal signal transduction in bats. Mol. Biol. Evol. 28, 7–12 (2011). 10.1093/molbev/msq207

